# Genetic diversity underpins forest ecosystem resilience

**DOI:** 10.64898/2026.11.26.769506

**Authors:** Marija Kravanja, Susan L. McEvoy, Mark Pickering, Marco Girardello, the FORGENIUS consortium, Santiago C. González-Martínez, Marjana Westergren

## Abstract

Climate change is increasing disturbance frequency and intensity, threatening biodiversity and ecosystem resilience, the capacity to withstand and recover from environmental perturbations. We test whether within-population genetic diversity enhances forest tree resilience and whether this relationship varies among species. We combine genetic and remote sensing data from 213 populations designated as genetic conservation units, representing 23 species across Europe to assess the relationship between genetic diversity (Nei’s gene diversity, *H*_s_; and nucleotide diversity, π) and resilience, estimated via restoration rate metrics (*λ_AC1_* and *λ_var_*) derived from temporally consistent 19-year time series of vegetation performance obtained by remote sensing, using mixed-effects models fitted in a Bayesian framework. Our results show an overall positive association between genetic diversity (*H*_s_) and resilience (*λ_AC1_*), although its strength and direction may differ across species. The findings highlight the importance of conserving and enhancing within-species genetic variation to maintain forest stability under ongoing environmental change.

## Introduction

Climate change, biodiversity, and resilience are tightly interconnected determinants of ecosystem health. Climate change accelerates biodiversity loss and at the same time increases the frequency and intensity of disturbances worldwide (Grünig et al. 2026; Patacca et al. 2023; Schelhaas et al. 2003; Senf & Seidl 2021a), pushing ecosystems beyond their historical ranges of variability. Because biodiversity contributes to the capacity of ecosystems to withstand and respond to disturbances and environmental change, its erosion may increase the risk of abrupt ecological shifts and the reaching of ecological tipping points, potentially leading to a dangerous self-reinforcing feedback in the land-climate system. Conversely, ecosystems with greater resilience are better able to buffer the impacts of climate change (Elmqvist et al. 2003; Falk et al. 2022; Holling 1973) and maintain the ecosystem functions and services on which human societies depend.

Biodiversity is currently declining at unprecedented rates (Exposito-Alonso et al. 2022; IPBES 2019; Richardson et al. 2023). Its contribution to ecosystem resilience can operate at different levels of biological organisation. Functional diversity results from the mixing of species that perform different ecological functions and can stabilise ecosystem processes under environmental variability (Tilman 2001), while functional redundancy may allow ecosystem functions to persist when individual species decline or disappear (Walker 1992). At a more fundamental level, genetic diversity, the amount of genetic variation within and among individuals, populations, or species, is a foundational component of biodiversity (O’Brien et al. 2025). By generating individual differences in responses to environmental stress, it provides variation on which selection can act, which contributes to the maintenance of population long-term fitness and adaptive capacity under changing environmental conditions (Standish & Parkhurst 2024), yet its contribution to short-term ecosystem resilience remains poorly understood.

In theory, these properties make genetic diversity a key determinant of the resilience of forest ecosystems. Greater within-population genetic diversity can increase the probability that populations contain genotypes capable of tolerating drought, heat, pathogens, or other disturbances, thereby increasing the range of possible responses to environmental perturbations, both for the current and future tree generations. Positive effects of genetic diversity on resilience have been demonstrated in stress**-**exposed ecosystems dominated by relatively few species in marine environments including seagrass meadows (Massa et al. 2013; Reusch et al. 2005) or kelp forests (Wernberg et al. 2018). In forest trees, conceptual and review studies similarly emphasize that resilience depends on within-population genetic diversity, as genetically diverse populations are more likely to harbour stress-tolerant genotypes and maintain adaptive capacity under environmental change (Cavers & Cottrell 2015; Kremer et al. 2025; Prakash et al. 2024). However, the relationship between genetic diversity and resilience may not be universally positive and could be neutral or even negative following prolonged periods of stress that have filtered genetic variation (e.g., Konefal et al. 2024; Salo & Gustafsson 2016). Whether populations with greater genetic diversity are therefore measurably more resilient to environmental perturbations remains an important empirical question, particularly across multiple forest tree species and environmental contexts.

Testing this relationship requires a quantitative measure of ecosystem resilience. Ecosystem resilience is broadly defined as the ability of an ecosystem to withstand, absorb, and recover from environmental perturbation and disturbances (Holling 1973, 1996; Seidl & Turner 2022). Its quantification in forests is challenging because responses and recovery trajectories vary substantially with disturbance type and severity, climate, and forest management, and can involve changes in canopy cover, structure, carbon stocks, or species composition (Cerioni et al. 2024; Cole et al. 2014; De Marzo et al. 2023; Dobor et al. 2018; Seidl et al. 2014; Senf & Seidl 2021b). To address this challenge, the present study adopts the concept of *engineering resilience*, which captures the rate at which a system returns to its equilibrium following a perturbation (Bathiany et al. 2025). Within this framework, resilience can be quantified using restoration rates, which estimate the speed of recovery based on the theory of *critical slowing down* (CSD). This theory predicts that as a system approaches a tipping point, its equilibrium-restoring forces weaken and recovery becomes progressively slower (Dakos et al. 2012a; Smith et al. 2022). Restoration rates can be derived from temporal properties of ecosystem state variables, including lag-1 autocorrelation (AC1) and variance in time series of vegetation indicators such as NDVI (Normalised Difference Vegetation Index) and biomass. Such metrics have increasingly been applied to forest ecosystems to track changes in recovery dynamics, identify early warning signals of mortality, and reveal declining resilience across regions (Boulton et al. 2022; De Keersmaecker et al. 2015; Forzieri et al. 2022; Liu et al. 2019; Smith et al. 2022; Smith & Boers 2023).

In our study, we use 301 genetic conservation units (GCUs)–forest stands across Europe intended to safeguard the long-term evolutionary potential of European forests–representing 23 tree species. These are mostly managed forests and provide a robust representation of European forest biodiversity, subjected to varying perturbations and disturbances. These GCUs were recently characterised at the genome-wide level (Pinosio et al. 2026), generating an unprecedented resource on forest genetic diversity and paving the way for its integration with satellite-based observations. Using these data, we test whether within-population genetic diversity enhances resilience to environmental perturbations, assessed using remote sensing, across species with contrasting life-history strategies.

## Materials and Methods

### Sampling and population (GCU) characterisation

We focused on tree species of high economic, ecological and/or conservation importance, representing diverse life-history traits and resource-use strategies, sampled across their natural ranges (Table 1). The sampling included more than 7,000 trees (12–30 individuals per population) sampled in 301 forest stands designated as genetic conservation units (GCUs) from 23 tree species (Pinosio et al. 2026): *Abies alba* Mill., *Abies nebrodensis* (Lojac.) Mattei, *Betula pendula* Roth, *Castanea sativa* Mill., *Fagus sylvatica* L., *Fraxinus excelsior* L., *Malus sylvestris* (L.) Mill., *Picea abies* (L.) H. Karst, *Pinus halepensis* Mill., *Pinus nigra* J. F. Arnold, *Pinus pinaster* Aiton, *Pinus pinea* L., *Pinus sylvestris* L., *Populus alba* L., *Populus nigra* L., *Prunus avium* (L.) L., *Quercus ilex* L., *Quercus petraea* (Matt.) Liebl., *Quercus pubescens* Willd., *Quercus robur* L., *Quercus suber* L., *Taxus baccata* L. and *Torminalis glaberrima* (Gand.) Sennikov & Kurtto. Further details on the sampling design are provided in Pinosio et al. (2026).

**Table 1:** Tree species included in the study and their life history and resource economics traits. Seed dispersal: W wind, G&A gravity and non-avian animals, B birds; Mating system: O outcrossing, SI self-incompatible; Pollination mode: W wind, I insects; Sexual system: M monoecious, D dioecious; Growth: S slow, I intermediate, F fast; Resource acquisition: A acquisitive, I intermediate, C conservative; NA: data not available.

|  | Life history traits |  |  |  |  |  |  | Resource economics |  |
| Species | Seed dispersal | Age at maturity [years] | Lifespan [years] | Mating system | Pollination mode | Sexual system | Masting frequency [years] | Growth | Resource acquisition |
|---|---|---|---|---|---|---|---|---|---|
| *Abies alba* | W | 40-70 | >300 | O | W | M | 3-8 | S | C |
| *Abies nebrodensis* | W | NA | NA | NA | W | M | NA | NA | NA |
| *Betula pendula* | W | 5-20 | <100 | O | W | M | 3-4 | F | A |
| *Castanea sativa* | G&A | 5-20 | 100 - 300 | O, SI | W | M | 2-3 | I | A to I |
| *Fagus sylvatica* | G&A | 40-70 | 100 - 300 | O | W | M | 4-8 | S | C |
| *Fraxinus excelsior* | W | 5-20 | 100 - 300 | O | W | D | 1-2 | F to I | A |
| *Malus sylvestris* | G&A | 5-20 | <100 | SI | W | M | 1-4 | F to I | A to I |
| *Picea abies* | W | 20-40 | 100 - 300 | O | W | M | 4-6 | S | I to C |
| *Pinus halepensis* | W | 5-20 | 100 - 300 | O | W | M | 3-7 | I | A |
| *Pinus nigra* | W | 5-20 | 100 - 300 | O | W | M | 4-6 | I to S | C |
| *Pinus pinaster* | W | 5-20 | 100 - 300 | O | W | M | 4-7 | I | A |
| *Pinus pinea* | G&A | 5-20 | 100 - 300 | O | W | M | 3-5 | I | C |
| *Pinus sylvestris* | W | 5-20 | 100 - 300 | O | W | M | 3-5 | I to S | I |
| *Populus alba* | W | 5-20 | 100 - 300 | SI | W | D | 1-3 | F | A |
| *Populus nigra* | W | 5-20 | 100 - 300 | SI | W | D | 1-3 | F | A |
| *Prunus avium* | G&A | 5-20 | <100 | O | I | M | 1-2 | F | A |
| *Quercus ilex* | G&A | 20-40 | >300 | O | W | M | 1-5 | S | C |
| *Quercus petraea* | G&A | 20-40 | >300 | O | W | M | 1-5 | I | I to C |
| *Quercus pubescens* | G&A | 20-40 | >300 | O | W | M | 1-5 | I | I to C |
| *Quercus robur* | G&A | 20-40 | >300 | O | W | M | 1-5 | I | A to I |
| *Quercus suber* | G&A | 20-40 | >300 | O | W | M | 1-5 | S | C |
| *Torminalis glaberrima* | B | 20-40 | >300 | O, SI | I | M | 2-3 | I | I |
| *Taxus baccata* | B | 20-40 | >300 | O | W | D | 4-6 | S | C |

For each GCU, geographical data (longitude, latitude and altitude) and the GENSID environmental classification (Metzger et al. 2013) were retrieved from the European Information System on Forest Genetic Resources (EUFGIS, www.eufgis.org) (Table S1 in Supporting information). The GENSID zonation is based on a global environmental stratification that classifies the Earth’s land surface into environmentally homogeneous strata derived from key climatic variables. The zonation is implemented at a 30 arcsec spatial resolution and groups environments into a hierarchical set of 18 global environmental strata as well as 125 finer environmental strata (67 present in Europe).

### Genomic data and genetic diversity estimation

Eighteen species were genotyped using custom-designed Single Primer Enrichment Technology (SPET; Scaglione et al. 2019) probes at IGA Technology (Udine, Italy). *Pinus sylvestris* was genotyped with the PiSy50k Axiom array (Kastally et al. 2022), whereas *P. pinaster*, *P. pinea*, *Populus alba* and *Populus nigra* were genotyped using the multispecies 4TREE Axiom array (Guilbaud et al. 2026; Theraroz et al. 2024). Genotyping, library preparation, SNP filtering (allowing up to 80% missing data), duplicate sample removal, and summary population genetic statistics at the species level are described in Pinosio et al. (2026).

For 10 species (*B. pendula, F. sylvatica, F. excelsior, M. sylvestris, Populus alba, Populus nigra, P. avium, Q. petraea, Q. pubescens,* and *Q. robur*), datasets were further curated in order to exclude populations or individuals showing genetic evidence of taxonomic misidentification (a *Fagus orientalis* population initially identified as *F. sylvatica*), hybridisation with other native or non-native species (e.g., in *Populus* and *Fraxinus*), or atypical genetic composition putatively suggesting introgression of cultivated germplasm (e.g., in *Prunus avium*) (Table S2). The resulting curated dataset is hereafter referred to as V2 (versions V0 and V1 were presented in Pinosio et al. 2026). We then applied a more stringent filtering criterion than in Pinosio et al. (2026), removing individuals with more than 30% missing data to generate dataset V3. Finally, we excluded populations (GCUs) represented by fewer than 15 individuals from both the V2 and V3 datasets. The final datasets used in the study comprised 4,648 trees from 213 GCUs (Fig. 1; Table S1). Dataset V2 (≤80% missing data) contained between 4,840 (*P. pinea*) and 310,336 (*Q. petraea*) SNPs per species, whereas dataset V3 (≤30% missing data) included between 4,840 and 269,631 SNPs per species (Table S3).

**Fig. 1:**
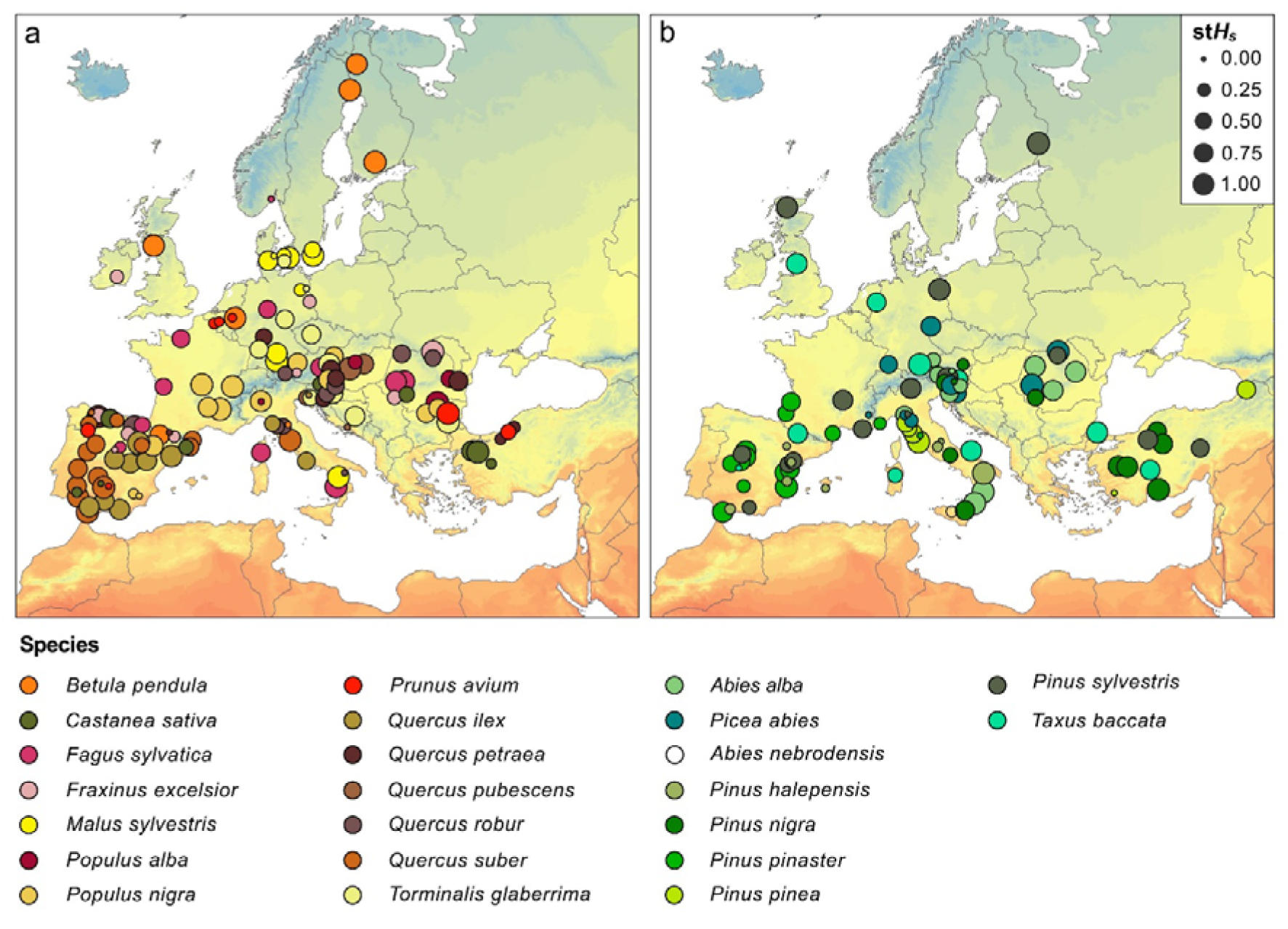
Map of standardised genetic diversity (st*H*_s_) for 14 broadleaf (a) and 8 conifer (b) species overlaid on the GENSID environmental strata (Metzger et al. 2013). H_s_ could not be standardised in *Abies nebrodensis* due to the existence of a single population. Some GCU location points were slightly shifted for better visibility.

From the genomic data, we estimated two measures of genetic diversity. Nucleotide diversity (π) was calculated for the 18 species with sequence data generated by SPET, while Nei’s gene diversity (*H*_s_) was estimated for all 23 species, including the five species genotyped using SNP arrays. We computed π, the average number of nucleotide differences per site between two randomly sampled sequences, using pixy v1.2.7.beta1 (Korunes & Samuk 2021), which accounts for missing data and invariant sites, on dataset V2. Because *H*_s_ relies on allele frequency estimates and is therefore more sensitive to missing data, we computed this statistics on the V3 dataset using the hierfstat package v0.5-11 (Goudet 2005) in R v4.2.2 (R Core Team 2024).

### Resilience metrics (restoration rates)

Under the CSD framework (Fig. 2, Supplementary Methods S1), declining resilience is reflected by increasing autocorrelation and variance in system dynamics. Commonly used indicators include lag-1 autocorrelation (AC1), which measures the correlation between consecutive observations in the system-state time series, as well as related derived statistics. Autocorrelation and variance metrics are widely used as simple indicators of the rate at which systems recover from disturbances (Bathiany et al. 2025; Dakos et al. 2024; Scheffer et al. 2009). Numerous large-scale ecosystem studies use AC1- and variance-based resilience metrics calculated from time series of remotely-sensed vegetation indices including NDVI or kNDVI (a nonlinear kernel transformation of NDVI) (Camps-Valls et al. 2021; Feng et al. 2021; Forzieri et al. 2022; Hirota et al. 2011; Pickering et al. 2025; Smith & Boers 2023; Verbesselt et al. 2016).

**Fig. 2:**
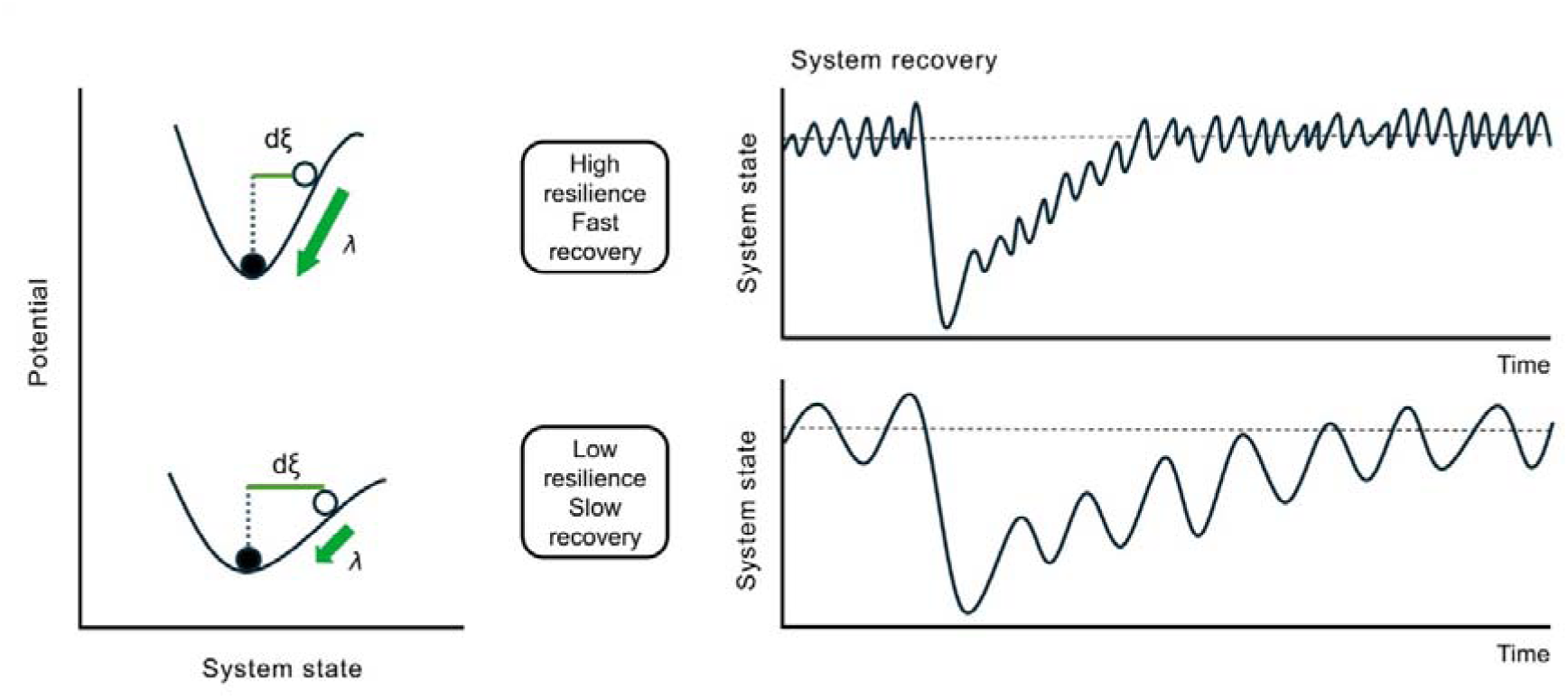
Conceptual representation of resilience metrics, i.e. restoration rates (*λ*_AC1_ and *λ_var_*) within a potential well. A high resilience system (above) exhibits a steep potential near the equilibrium and therefore a stronger restoration rate during perturbations. Correspondingly, we observe lower temporal autocorrelation and variance in the system time series. A low resilience system (below) exhibits a slower return to equilibrium, higher autocorrelation and higher variance.

For this study, resilience metrics based on AC1 and variance were derived from an eight-day kNDVI time series at the pixel level (0.05° resolution) corresponding to each GCU location. As a nonlinear extension of NDVI, kNDVI shows stronger correlations with primary productivity, and therefore vegetation performance, than NDVI or NIRv (Near-Infrared Reflectance of vegetation; Camps-Valls et al. 2021). The kNDVI time series was generated from daily reflectance data (500 m resolution) from the MODIS Terra (MOD09GA) and Aqua (MYD09GA) products, spanning 2003 to 2021 (a series of 19 years) (Vermote & Wolfe 2021), and processed in Google Earth Engine (Gorelick et al. 2017). The time series was masked with a binary forest mask to ensure a minimum 50% forest cover (without forest loss), as derived from the University of Maryland Global Forest Change product version 1.9 (Hansen et al. 2013). kNDVI data were assessed only within the growing season (when trees are physiologically more active and therefore most exposed and responsive to external perturbations), as determined with MODIS Land Cover Dynamics yearly data at 500 m resolution (Friedl et al. 2022). To ensure temporal consistency, only pixels with a kNDVI time series of at least 200 consecutive values were considered (with the majority of GCU sites containing over 400). The kNDVI time series at each location was then deseasonalised by subtracting the long-term (2003–2021) multi-year mean at each 8-day time step, in order to remove the dominant seasonal component and isolate short-term perturbations. Long-term trends, likely driven by climate change and vegetation greening, were also removed via linear regression fitting. From the time series, the lag-1 temporal auto-correlation (AC1) and variance were calculated.

Resilience was quantified through restoration rates (hereafter *λ*), which describe the exponential recovery of the system following perturbation (see Supplementary Methods S1). Specifically, *λ_AC1_* was derived as the natural logarithm of the slope from a linear regression of X_t+1_ on X_t_, where X represents the deseasonalised, detrended kNDVI residual time series at time t, and at the shift by one time step, t+1. The variance-derived restoration rate, *λ_var_*, was based on kNDVI variance via the relation:

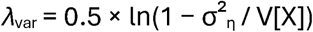

where σ²_η_ is the variance of the regression residuals.

More negative values of *λ*_AC1_ and *λ*_var_ indicate a faster exponential recovery and therefore a more resilient system.

### Model construction

We fitted mixed-effects models in a Bayesian framework to assess whether genetic diversity metrics (*H*_s_, π) are positively associated with ecosystem resilience, quantified via restoration rates (i.e. *λ_AC1_*, *λ_var_*, with more negative values corresponding to higher resilience), using the R package brms v2.23.0 (Bürkner 2017, 2018, 2021), which implements Hamiltonian Monte Carlo sampling via Stan (Carpenter et al. 2017). Sites with missing response values, that is, areas not present in the kNDVI time series (for example, due to insufficient overall forest cover in the wider pixel or insufficient kNDVI observations in the time series), were automatically excluded during model fitting.

We used three complementary model formulations to distinguish an overall multi-species relationship while accounting for differences in genotyping methods (*model 1*), test the robustness of this relationship within the methodologically homogeneous SPET dataset (*model 2*), and assess whether the strength and direction of the relationship varied among species (*model 3*).

Because species were genotyped using different technologies (SPET or SNP arrays), which could introduce biases in genetic diversity estimates, the first model, fitted across all 23 species, used genetic diversity estimates standardised at the species level:

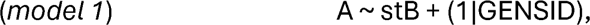

where A is the restoration rate, either *λ_AC1_* or *λ_var_*, stB is Nei’s gene diversity (*H*_s_) standardised at the species level, and GENSID is the global environmental stratification identifier (29 levels, 202 observations; Metzger et al. 2013). The random intercept accounts for spatial variation in ecological conditions that could influence both genetic diversity and resilience. Models were fitted using a Gaussian likelihood, with four chains run for 10,000 iterations each (1,000 warmup), and sampler *settings set to adapt_delta = 0.99 and max_treedepth = 15. Convergence was assessed via R̂ and* bulk/tail effective sample size (ESS) diagnostics, and model fit was evaluated using posterior predictive checks and leave-one-out (LOO) cross-validation. A directional hypothesis test was used to assess whether the st*H*_s_ coefficient was significantly negative, Pr(β < 0), using the hypothesis() function.

The second model was similar in objectives to the first but used only the 17 species genotyped with SPET (160 GCUs), did not standardise genetic diversity at the species level (instead treating species as a grouping factor to account for residual correlations among populations), and excluded *A. nebrodensis*, which was represented by the single existing population in the dataset. This approach allowed us to evaluate the robustness of the genetic diversity–resilience relationship within a methodologically homogeneous subset:

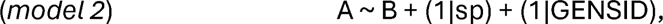

where A is the restoration rate, either *λ_AC1_* or *λ_var_*, B is the genetic diversity metric (π or *H*_s_), sp (17 levels) is the random factor grouping species, and GENSID (27 levels) is the random effect of the environmental strata. The model was fitted using the same specifications as *model 1*.

In the third model, we assessed the species-specific component of the relationship between genetic diversity and resilience by extending the base model to include a genetic diversity × species interaction term:

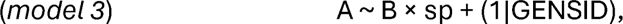

where A is the restoration rate, either *λ_AC1_* or *λ_var_*, B is the genetic diversity metric (π or *H*_s_), sp is the tree species, and GENSID is the random effect of the environmental strata. The model was fitted using the same 17-species subset (160 GCUs, 27 GENSID levels) and the same specifications as *model 2,* except for max_treedepth, which was increased to 25 to accommodate the more complex posterior geometry arising from the species-specific slopes. Species-specific slopes were derived from the posterior draws by adding each species’ interaction coefficients to the slope of the reference species, *Abies alba*. For each of the 17 species, we summarised the posterior distribution of slopes using the mean and one-sided 95% credible intervals (CIs), and calculated the posterior probability that the slope was negative, Pr(β < 0), reflecting the expected inverse relationship between genetic diversity and restoration rates (i.e. a positive relationship with resilience).

Finally, we used the GGPLOT2 package (Wickham 2016) in R v4.2.2 (R Core Team 2024) for data visualisation and ArcMap 10.8.1 (Esri 2020) for map construction.

## Results

Using mixed-effects models fitted in a Bayesian framework, we investigated whether genetic diversity, expressed as Nei’s gene diversity (*H_s_*, Fig. 3) and nucleotide diversity (π), was positively correlated with forest resilience, quantified via restoration rates (i.e. more negative restoration rate values, *λ*_AC1_ or *λ*_var_) obtained from a 19-year remote sensing time series, while controlling for potential environmental variation.

**Fig. 3:**
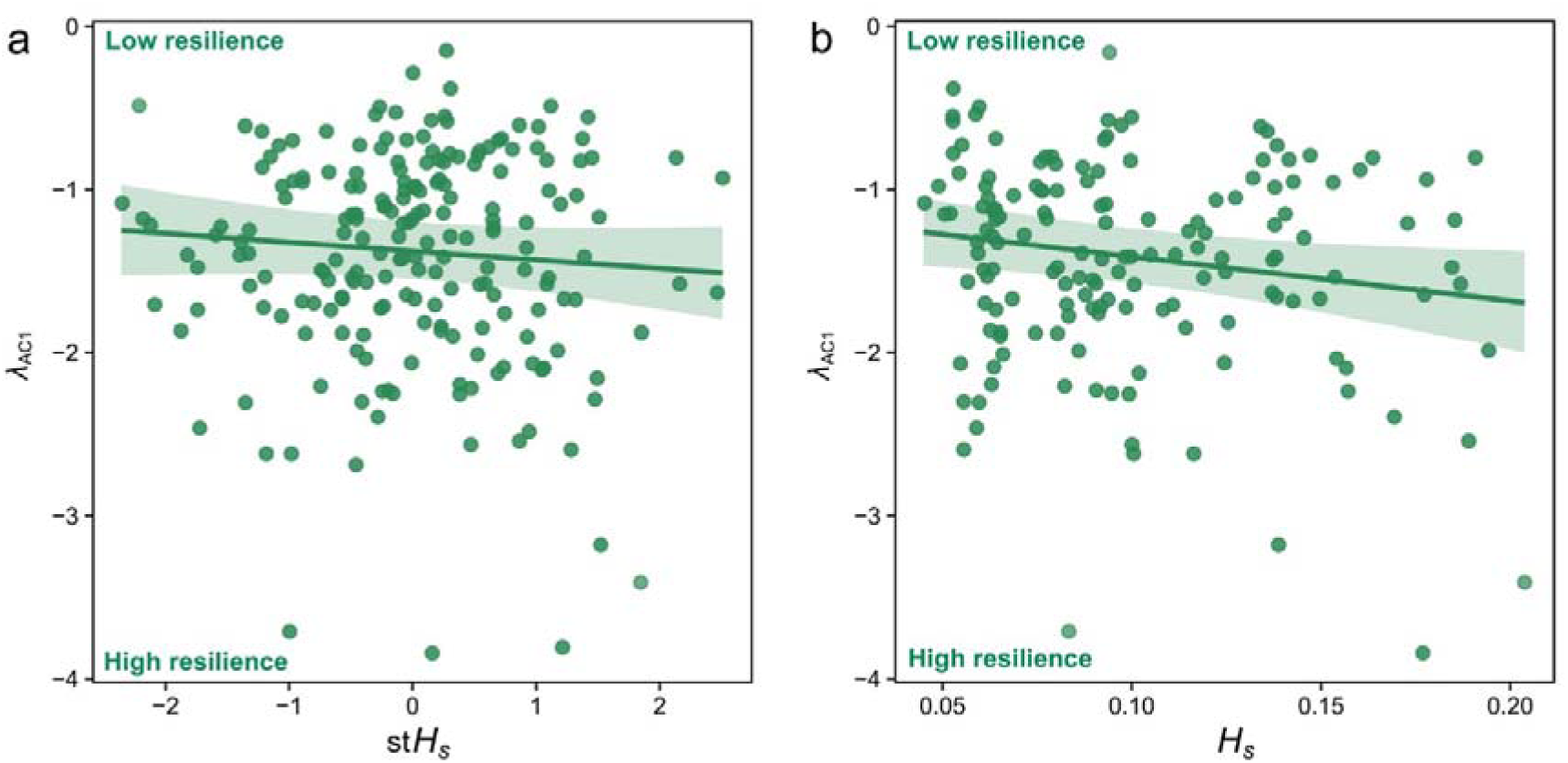
Significant association between (a) species-standardised Nei’s gene diversity (st*H*_s_; 23 species, *model 1*) and lag-1 temporal auto-correlation restoration rate (*λ_AC1_*), and (b) Nei’s gene diversity (*H*_s_; 17 species, *model 2*) and lag-1 temporal auto-correlation restoration rate (*λ*_AC1_).

Species-standardised Nei’s gene diversity (st*H*_s_; *model 1*; Fig. 3a; Table S4 in Supplementary Information), including all 23 species, was negatively associated with *λ*_AC1_ (β = -0.08; one-sided 95% CIs: -0.16, 0.00), with the directional hypothesis test providing strong support for a negative effect (Pr(β < 0) = 0.96, evidence ratio = 23.3). Variance among bioclimatic zones (GENSID) in the intercept was substantial (σ^2^_GENSID_ = 0.14, 95% CIs: 0.04, 0.34), and lower than, but of the same order of magnitude as the residual variance (σ^2^_RES_ = 0.34, 95% CIs: 0.27, 0.42). All parameters showed good convergence (R̂_max_ < 1.01; bulk-ESS and tail-ESS > 1,000; no divergent transitions; Table S5). This result was further supported by models fitted to the methodologically homogeneous 17-species subset (*model 2*; Fig 3b; Table S4 in Supplementary Information), in which Nei’s gene diversity (*H*_s_) showed a negative association with *λ*_AC1_ (β = -2.74; one-sided 95% CIs: -5.35, -0.15), with a high posterior probability of a negative effect (Pr(β < 0) = 0.96, evidence ratio = 23.4). Models using nucleotide diversity (π) or *λ_var_* provided no evidence for slopes different from zero (Table S4 in Supplementary Information).

Finally, we assessed species-specific effects on the relationship between genetic diversity and resilience (*model 3*; 17 species). For most species, there was limited support for a negative association between genetic diversity and restoration rates (Fig. 4; Table S6). *Castanea sativa* was the notable exception, with strong evidence for a negative association in models including both Nei’s gene diversity (*H*_s_; Fig. 4a) or nucleotide diversity (π; Fig. 4b) in relation to *λ_AC1_* (Pr(β < 0) > 0.99 in both cases). Other species showed more moderate support for negative associations, with Pr(β < 0) > 0.9 for *H*_s_ in *Quercus ilex* and *Betula pendula*, and for π in *Torminalis glaberrima* and *Betula pendula* (Table S6). *Quercus ilex* and *Picea abies* also showed high posterior probabilities of a negative association between *H*_s_ and the variance-based restoration rate, *λ_var_* (Pr(β < 0) = 0.95 and 0.99, respectively; Table S6). Species showing negative associations did not share any particular life-history trait or resource-use strategy (Table 1).

**Fig. 4:**
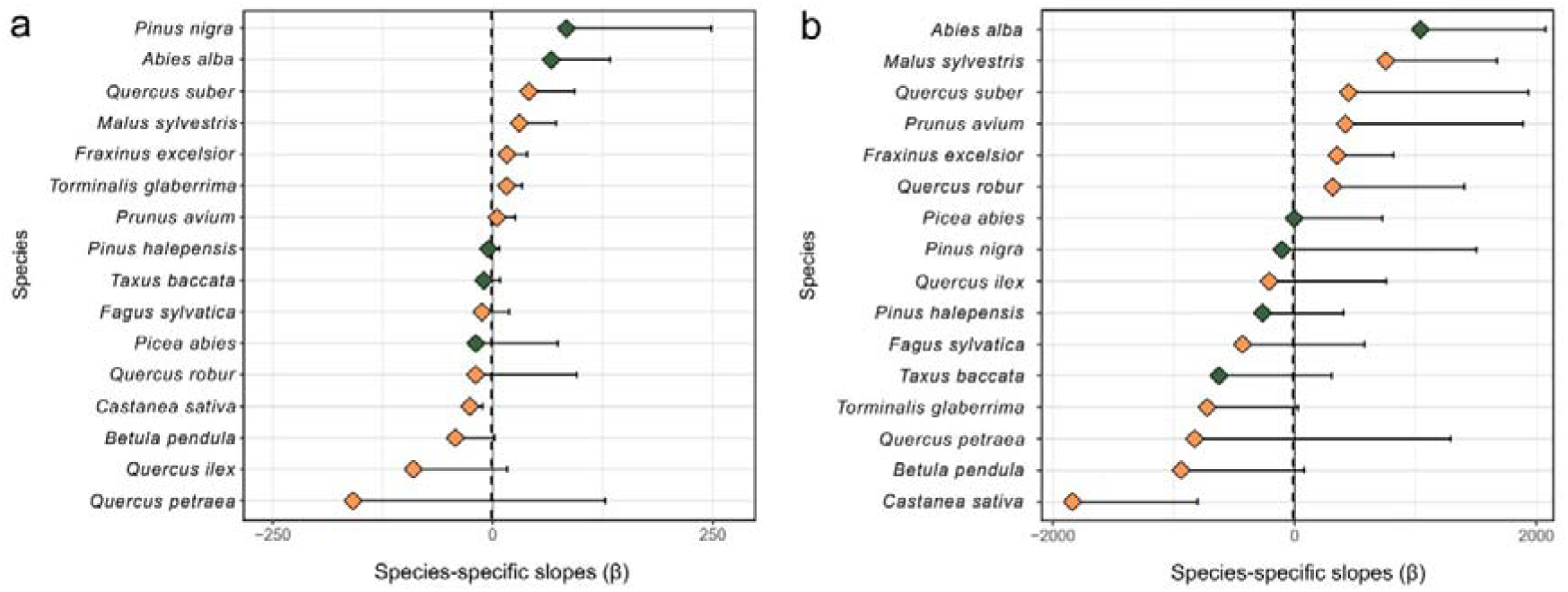
Species-specific slopes relating (a) Nei’s gene diversity (*H*_s_) and (b) nucleotide diversity (π) to *λ_AC1_* (*model 3*). Posterior means (green diamonds for conifer, orange for broadleaf species) with one-sided 95% credible intervals (CIs) are shown for 16 tree species genotyped using SPET. *Quercus pubescens* was excluded because of the large CIs resulting from low sample size (*N* = 4). More negative slopes indicate stronger positive associations between genetic diversity and resilience. Numerical data and posterior probabilities of negative associations, Pr(β < 0), are available in Table S6.

## Discussion

This study provides evidence that genetic diversity is associated with differences in resilience to environmental perturbations in European tree species. However, the strength and direction of this relationship vary considerably across species, and the observed variation does not appear to follow any clear pattern in relation to species’ life-history traits or resource-use strategies.

Greater species diversity often enhances resistance, recovery, and long-term stability under environmental change, although these effects are not universal (Bauhus et al. 2017; Schnabel et al. 2021). Similarly, within-population genetic diversity may enhance forest resilience through complementarity and biological insurance. Complementarity arises when differences among species, functional groups, or genotypes promote more complete or efficient resource use (Barry et al. 2019). In eelgrass (*Zostera marina*), for example, genotypic diversity led to greater biomass, plant density, and faunal abundance during recovery from a heatwave (Reusch et al. 2005), while evidence for genotype complementarity in trees has been reported in short-rotation willow coppices (Hoeber et al. 2018). Pretzsch (2021) provides further, albeit indirect, support for this mechanism at the within-species level in *Picea abies*, where differences in crown allometry and spatial niche use affected competition and growth. In our study, greater genetic diversity within GCUs may similarly increase variation in functionally relevant traits, promoting complementary resource use among individuals and thereby enhancing resilience in existing populations.

Genetic diversity may also provide biological insurance because genotypes can respond differently, and often asynchronously, to environmental fluctuations (Loreau et al. 2021). Functional redundancy and differential species responses promoted faster recovery in species-rich neotropical forests (Adolf et al. 2020), while, at the within-species level, *Picea glauca* populations from drier environments maintained growth more effectively under increasing drought (Depardieu et al. 2020). More broadly, standing genetic variation in functional genes can generate a range of responses to stress, for example through asynchronous phenology or variation in drought-tolerance strategies, increasing the likelihood that some individuals withstand or recover rapidly from perturbations (Eisenring et al. 2023). Higher genetic diversity within GCUs in our study may therefore have strengthened insurance effects and supported faster population- and stand-level recovery after perturbations. However, the short-term ecological benefits of genetic diversity found in our study do not necessarily translate into greater capacity to respond to selection and long-term adaptive potential (Abson et al. 2026).

Some characteristics of forest trees can accelerate and broaden short-term responses to perturbations, thereby enhancing resilience despite their typically long generation times. These include polygenic architectures, phenotypic plasticity (including GxE interactions), and gene flow or introgression (Kremer et al. 2025). Many fitness-related traits are highly polygenic, allowing multiple allele combinations to produce similar phenotypes and thereby creating genetic redundancy (de Miguel et al. 2022; Kremer et al. 2025). Such architectures can facilitate rapid responses to perturbations from standing within-population genetic diversity, as demonstrated for oak and ash (Metheringham et al. 2025; Saleh et al. 2022). Genetically based plasticity may likewise enable some genotypes to adjust physiology, morphology, or gene expression more effectively under changing conditions (Miryeganeh & Armitage 2025; Pazzaglia et al. 2021). Finally, gene flow and adaptive introgression can introduce alleles from other populations or species, increasing variation at stress-relevant loci and potentially accelerating short-term responses to perturbations (Kremer et al. 2012, 2025; Leroy et al. 2020). Although we excluded clear cases of recent population-wide hybridisation, historical introgression would still remain represented in the genome and may therefore have contributed to the genetic diversity captured in our analyses.

The contrasting species-specific effects on the relationship between genetic diversity and restoration rates observed in this study suggest that genetic diversity may not be a universal driver of resilience. Only a handful of species showed relationships consistent with the multispecies correlation, most notably *Castanea sativa*, and to a lesser extent *Betula pendula*, *Quercus ilex, Picea abies* and *Torminalis glaberrima*. However, these species-specific estimates should be interpreted with caution, as their credible intervals are relatively large, likely reflecting the lower numbers of GCUs within individual species compared with the multispecies models (Fig. 4; Table S6). Descriptively, no consistent pattern emerged across life-history traits or resource-use strategies (Table 1), although these relationships were not formally tested due to the still limited number of species included in *model 3* (17 species). Previous studies nevertheless suggest that forest resilience may depend on ecological strategies, including fast–slow resource economics and hydraulic traits (Allerton et al. 2025; Capdevila et al. 2022), as well as on life-history strategies that influence the magnitude of population responses to disturbances and the rate of recovery (Capdevila et al. 2022). However, these relationships are often context-dependent (Stott et al. 2024), which, in addition to low sample sizes and ensuing uncertainty, may also partly explain the absence of consistent associations across species in our Europe-wide study.

Our results indicate that *H*_s_ was more sensitive than π for detecting an association between genetic diversity and restoration rates (Tables S4 and S6 in Supplementary Information). Contrasting results likely reflect the distinct components of genetic diversity captured by each metric. Nei’s gene diversity, *H*_s_, primarily reflects allele frequencies at polymorphic sites, whereas π reflects the average genetic diversity across all sequenced sites, taking into account also the invariant sites (Nei 1987; Tajima 1989). Thus, biological processes such as natural selection, variation in life-history traits and mating systems, and changes in effective population size can differentially affect *H*_s_ and π. For example, Goodall-Copestake et al. (2012) reported distinct relationships between haplotype diversity and π across multiple animal populations, highlighting how the two metrics scale differently with underlying variation. Consequently, species with strong population structure, limited sampling (e.g., *Q. pubescens*, which is only represented by four GCUs) or a particular demographic history, may show differing association of genetic diversity with restoration rates depending on the metric used.

In our study, only the lag-1 autocorrelation restoration rate, *λ*_AC1_, showed a significant association with genetic diversity, suggesting that genetic diversity is more closely linked to recovery rates than to temporal variability. Whilst the two indicators used, *λ_AC1_* and *λ_var_*, are both linked to resilience and can act as a robustness check on the other, they can also be sensitive to different sources of bias (Smith et al. 2022). Variance-based metrics are particularly susceptible to changes in the driving noise, such as environmental and measurement noise, where AC1-derived metrics tend to be more robust (Dakos et al. 2012b, 2015, 2024). Indeed, a similar study relating *λ_AC1_* and *λ_var_* to structural diversity in European forests found a stronger association for the autocorrelation metric than for *λ*_var_ (Pickering et al. 2025). The same pattern in our study likely reflects substantial environmental heterogeneity in the dataset, despite accounting for GENSID environmental strata in the models, and highlights the importance of local factors such as microclimate, soil conditions or forest management (Carnicer et al. 2021; Redmond et al. 2018; Yan et al. 2026). Additionally, if the genetic diversity is primarily affecting the speed of recovery from perturbations (rather than the size of the response), then the impact on vegetation dynamics is more likely to be captured through autocorrelation than variance (Supplementary Methods S1; Dakos et al. 2012b).

Coupling remote sensing data with genetic data, as in our study, relies on multiple assumptions and should be interpreted with caution. Resilience inferred from kNDVI time series reflects temporal dynamics in canopy properties, such as leaf area, pigment content, and water status, rather than demographic or structural processes at the population level (Camps-Valls et al. 2021). Consequently, studies based on kNDVI-derived resilience may underestimate or obscure diversity-resilience relationships, because kNDVI primarily captures short-term canopy-level physiological responses that are only partially linked to the mechanisms through which genetic diversity influences resilience. Future studies should use multiple spectral indexes, and complement remote sensing with field-based measurements collected before and after disturbance, and after recovery, alongside genetic data collected over the same periods, for example through genetic monitoring (Bajc et al. 2021). Studies based on remotely sensed resilience metrics often draw on extensive Earth Observation datasets comprising thousands of observations or pixels, whereas comparable sample sizes are considerably more difficult to achieve in population-genetic and plot-level studies. This is particularly true for species represented by few GCUs in our study (e.g., *Quercus pubescens*), for which additional data collection would help increase sample sizes and improve the robustness of species-specific estimates. Additionally, combining resilience data from remote sensing with field plot-level data introduces a spatial mismatch between the 0.05° kNDVI pixel resolution and the typical spatial extent of GCU stands. The 0.05° resolution is consistent with the standard resolution used for CSD-based resilience estimation and is required to ensure sufficient stability in the satellite footprint and signal-to-noise ratio, as well as consistent temporal density and record length (Duveiller et al. 2021; Smith & Boers 2023). This spatial mismatch is partly mitigated by the fact that CGUs are generally selected within continuous forest stands and are assumed to be representative of the wider population in terms of species and genetic composition.

Further limitations should be considered when interpreting these results. First, although we detected a relationship between genetic diversity and restoration rates, causality cannot be inferred, as unmeasured factors (e.g., management history, stand age, fragmentation, or disturbance regimes) may influence both. Second, despite spanning 19 years, the satellite record is short relative to tree generation times and may not capture long-term recovery dynamics. Finally, uneven sample sizes across species and variation in disturbance exposure limit species-level inference. These constraints do not invalidate the observed association between genetic diversity and restoration rates, but they restrict its generality, suggesting that genetic diversity contributes to resilience in a context-dependent manner, particularly through recovery rates rather than consistent effects across species and disturbance regimes.

## Conclusion

Overall, our study suggests that genetic diversity enhances forest resilience, although this relationship may vary across species. These findings underscore the importance of conserving not only forest species diversity but also their genetic diversity to support long-term forest resilience and stability. Forest management should therefore account for the potential vulnerabilities associated with low genetic diversity and adopt silvicultural practices and regeneration strategies that support its preservation. Complementary measures, such as genetic monitoring and *in situ* and *ex situ* conservation, can further support the maintenance of ecosystem resilience. Future research should extend this work across a broader range of forest types and disturbance regimes, with particular emphasis on characterising populations before and after disturbance. It should also further investigate how genetic diversity in foundational species influences ecosystem functioning and recovery. Together, these efforts will provide the empirical basis needed to guide adaptive management strategies aimed at maintaining diverse and resilient forests under ongoing environmental change.

## Author Contributions

MW and SCGM designed the research. MK, SCGM, and MW conducted formal analysis, with SM calculating π, and MP and MG calculating the resilience indicators. CA, RA, SC, SCGM, DG, BH, SO, AP, TP, IS, GGV, and MW performed species and tree identity checks. MK prepared the figures and wrote the first draft of the manuscript, and all authors contributed substantially to revisions.

## Data and code accessibility

The VCF files used for the analyses are available from the Zenodo repository via DOI <u>10.5281/zenodo.22791708</u>, while all other data is provided in the Supporting Information. The code used for data filtering and analyses is available at Pinosio et al. (2026) and https://github.com/marija55k/Genetic-diversity-underpins-forest-ecosystem-resilience.

## Acknowledgements

This research was funded by the European Union’s Horizon 2020 research and innovation programme under grant agreement No 862221 (FORGENIUS), and the Slovenian Research Agency (P4-0107, J7-50231 and 58170). We thank Eduardo Notivol from CITA Aragon for providing information on Spanish GCUs. MG was partially supported by the ICONEEx project, funded by the Environmental Protection Agency (EPA) (grant no. 2022-NE-1138).

