## Supporting_information for "Genetic diversity underpins forest ecosystem resilience"

The following Supporting information is provided:

**Table S1**: Genetic conservation units (GCUs) included in the analyses. The table includes the species, EUFGIS code of the GCU (www.eufgis.org), latitude (Lat), longitude (Long), altitude (Alt), global environmental stratification (GENSID), aggregated global environmental zone (GEnZ), number of individuals in the final dataset ($N$), Nei's gene diversity ($H_s$), nucleotide diversity ($\pi$), lag-1 autocorrelation restoration rates ($\lambda_{\text{AC1}}$), and variance-based restoration rates ($\lambda_{\text{var}}$). Values are rounded to 4 decimal places.

**Table S2:** Genetically characterised samples and populations (GCUs) excluded from the final dataset compared to Pinosio et al. (2026). The table includes the species, EUFGIS code of the GCU (www.eufgis.org), reason for removal, individuals removed, and curation stage at which the samples were removed.

**Table S3:** Number of SNPs in filtered datasets at various maximum missing data thresholds: 0.8 (the one used in Pinosio et al. 2026), 0.5 (an intermediate value), and 0.3 (the one used in this study).

**Table S4:** Summary of mixed-effects models fitted in a Bayesian framework, including model specifications, fixed-effect estimates, and directional hypothesis tests. One-sided 95% credible intervals (CIs) for predictors are reported because we specifically test for a negative correlation between genetic diversity and restoration rates, corresponding to a positive correlation with resilience. $N$: number of observations.

**Table S5:** Summary of mixed-effects models fitted in a Bayesian framework reporting convergence diagnostics and leave-one-out (LOO) cross-validation metrics. Reported metrics include the maximum $\hat{\text{R}}$, minimum bulk effective sample size (ESS), number of divergent transitions, expected log predictive density $\text{elpd}_{\text{LOO}}$, effective number of parameters $p_{\text{LOO}}$, LOO information criterion (LOOIC), and the percentage of observations with flagged Pareto $k$ values. Standard errors (SE) are provided for LOO-based metrics. $\hat{\text{R}}$, ESS, and divergent transitions assess MCMC convergence, while Pareto $k$ values evaluate the reliability of the LOO approximation.

**Table S6:** Species-specific slopes relating genetic diversity to restoration rates (*model 3*) for the 17 tree species genotyped using SPET. The table reports posterior mean slopes, one-sided 95% credible intervals (CIs), and posterior probabilities of a negative association. More negative slopes indicate a stronger negative association between genetic diversity and restoration rates, corresponding to a stronger positive association with resilience.

**Supplementary Methods S1**: Theoretical basis for the estimation of resilience from vegetation time series.

**Table S1**: Genetic conservation units (GCUs) included in the analyses. The table includes the species, EUFGIS code of the GCU (www.eufgis.org), latitude (Lat), longitude (Long), altitude (Alt), global environmental stratification (GENSID), aggregated global environmental zone (GEnZ), number of individuals in the final dataset ($N$), Nei's gene diversity ($H_s$), nucleotide diversity (π), lag-1 autocorrelation restoration rates ($\lambda_{AC1}$), and variance-based restoration rates ($\lambda_{var}$). Values are rounded to 4 decimal places.

| Species | GCU (EUFGIS) | Lat | Long | Alt | GENSID | GEnZ | $N$ | $H_s$ | π | $\lambda_{AC1}$ | $\lambda_{var}$ |
|---|---|---|---|---|---|---|---|---|---|---|---|
| *Abies alba* | AUT00179 | 47.1078 | 13.2239 | 1583 | F12 | Extremely Cold Mesic | 22 | 0.0860 | 0.0023 | -1.9908 | -2.0990 |
| | AUT00215 | 47.4550 | 14.7058 | 1168 | G8 | Cold Mesic | 21 | 0.0804 | 0.0021 | -1.4776 | -1.7564 |
| | DEU00114 | 48.2275 | 12.8419 | 414 | J3 | Cool temperate Moist | 16 | 0.0836 | 0.0019 | -3.7108 | -1.4509 |
| | ITA00029 | 39.1379 | 16.6604 | 1582 | G13 | Cold Mesic | 17 | 0.0937 | 0.0021 | -1.6761 | -1.2616 |
| | ITA00260 | 44.3680 | 10.0877 | 1450 | G13 | Cold Mesic | 24 | 0.0868 | 0.0025 | -1.3913 | -1.1409 |
| | ITA00271 | 38.1384 | 15.8642 | 1700 | J3 | Cool temperate Moist | 21 | 0.0932 | 0.0023 | -1.0905 | -1.0718 |
| | ROU00104 | 45.2668 | 24.0798 | 1429 | G8 | Cold Mesic | 20 | 0.0905 | 0.0021 | -1.5774 | -1.5251 |
| | ROU00358 | 46.7789 | 22.5826 | 852 | H5 | Cool temperate Dry | 23 | 0.0912 | 0.0025 | -1.7595 | -1.6490 |
| | ROU00389 | 45.9963 | 26.7334 | 586 | H5 | Cool temperate Dry | 23 | 0.0911 | 0.0022 | -0.8880 | -0.8235 |
| | SVN00023 | 45.6231 | 14.4664 | 852 | J1 | Cool temperate Moist | 25 | 0.0877 | 0.0028 | -1.6461 | -1.2592 |
| | SVN00025 | 46.2633 | 14.0489 | 1193 | G8 | Cold Mesic | 25 | 0.0833 | 0.0027 | -1.7769 | -1.9559 |
| *Abies nebrodensis* | ITA00252 | 37.8387 | 14.0287 | 1627 | H9 | Cool temperate Dry | 19 | 0.2449 | 0.0026 | -1.2513 | -1.1109 |
| *Betula pendula* | ESP00337 | 42.6785 | -0.3173 | 1097 | G13 | Cold Mesic | 22 | 0.0947 | 0.0035 | -2.2501 | -1.7992 |
| | FIN00020 | 67.7397 | 24.8545 | 202 | F15 | Extremely Cold Mesic | 15 | 0.0982 | 0.0034 | -1.4164 | -2.0385 |
| | FIN00046 | 61.0287 | 24.5665 | 153 | G9 | Cold Mesic | 24 | 0.1019 | 0.0040 | -2.1259 | -1.7893 |
| | GBR00014 | 55.0530 | -4.0851 | 90 | J1 | Cool temperate Moist | 17 | 0.0993 | 0.0036 | -2.2549 | NA |
| | ITA00243 | 43.6100 | 11.7100 | 1076 | J3 | Cool temperate Moist | 24 | 0.0775 | 0.0033 | -1.1795 | -1.4937 |
| | NLD00013 | 51.1781 | 6.1180 | 72 | J5 | Cool temperate Moist | 24 | 0.1001 | 0.0040 | -2.5652 | -2.4400 |
| | SWE00093 | 66.5531 | 23.6336 | 243 | F15 | Extremely Cold Mesic | 22 | 0.1007 | 0.0038 | -1.5850 | NA |
| *Castanea sativa* | AUT00079 | 46.6467 | 14.8742 | 450 | J3 | Cool temperate Moist | 22 | 0.1541 | 0.0023 | -2.0368 | -1.1644 |
| | ESP00069 | 37.9034 | -6.6200 | 695 | K9 | Warm temperate Mesic | 23 | 0.1427 | 0.0022 | -0.9529 | -1.0977 |

| | | | | | | | | | | | |
|---|---|---|---|---|---|---|---|---|---|---|---|
| | ESP00087 | 38.5751 | -4.5155 | 791 | K9 | Warm temperate Mesic | 23 | 0.1384 | 0.0021 | -0.7311 | -0.8196 |
| | ESP00287 | 43.1767 | -5.2964 | 1372 | G13 | Cold Mesic | 16 | 0.1773 | 0.0024 | -1.6453 | -1.3650 |
| | ESP00379 | 41.9016 | 2.4264 | 763 | K1 | Warm temperate Mesic | 22 | 0.1571 | 0.0023 | -2.2370 | NA |
| | ROU00146 | 45.0779 | 22.9438 | 439 | H9 | Cool temperate Dry | 21 | 0.1603 | 0.0023 | -0.8792 | -0.8384 |
| | TUR00057 | 40.4617 | 27.9067 | 284 | K5 | Warm temperate Mesic | 20 | 0.1868 | 0.0027 | -1.5809 | -1.3292 |
| | TUR00218 | 39.1250 | 28.7111 | 932 | I4 | Cool temperate Xeric | 20 | 0.1426 | 0.0020 | -1.6872 | -1.9065 |
| | TUR00258 | 40.3856 | 28.3056 | 258 | K5 | Warm temperate Mesic | 22 | 0.2038 | 0.0031 | -3.4087 | -1.2580 |
| *Fagus sylvatica* | AUT00207 | 47.5536 | 14.8442 | 1061 | G8 | Cold Mesic | 25 | 0.1255 | 0.0038 | -1.8162 | -1.9317 |
| | DEU00071 | 51.7225 | 9.6742 | 417 | G13 | Cold Mesic | 18 | 0.1238 | 0.0035 | -1.4229 | -1.3570 |
| | ESP00179 | 41.2322 | -3.3513 | 1638 | H5 | Cool temperate Dry | 17 | 0.1115 | 0.0032 | -1.4028 | -1.4087 |
| | ESP00263 | 43.0468 | -1.8769 | 587 | J4 | Cool temperate Moist | 19 | 0.1194 | 0.0034 | -1.2667 | -1.2579 |
| | FRA00029 | 41.8500 | 9.1167 | 1475 | G13 | Cold Mesic | 20 | 0.1274 | 0.0036 | -1.0512 | -1.2951 |
| | FRA00042 | 46.1331 | -0.3734 | 85 | K1 | Warm temperate Mesic | 16 | 0.1223 | 0.0033 | -1.0656 | -0.9026 |
| | FRA00046 | 49.4167 | 0.7167 | 110 | J5 | Cool temperate Moist | 19 | 0.1245 | 0.0034 | -2.0643 | -1.3340 |
| | ITA00178 | 39.4877 | 16.0578 | 921 | J5 | Cool temperate Moist | 22 | 0.1388 | 0.0040 | -3.1775 | -1.7105 |
| | NOR00005 | 59.1958 | 10.0497 | 197 | G8 | Cold Mesic | 22 | 0.1083 | 0.0031 | -1.7379 | -1.8430 |
| | ROU00077 | 45.9803 | 23.0126 | 574 | H9 | Cool temperate Dry | 23 | 0.1347 | 0.0039 | -0.8198 | -0.7668 |
| | ROU00467 | 45.9377 | 22.4553 | 589 | J5 | Cool temperate Moist | 22 | 0.1341 | 0.0038 | -0.6163 | -0.5910 |
| *Fraxinus excelsior* | AUT00168 | 47.2553 | 12.5706 | 1020 | G13 | Cold Mesic | 22 | 0.0823 | 0.0047 | -2.2058 | -1.5635 |
| | DEU00166 | 51.9900 | 14.2700 | 59 | H9 | Cool temperate Xeric | 21 | 0.0897 | 0.0049 | -1.7286 | -2.0239 |
| | ESP00172 | 40.8696 | -3.9257 | 1600.5 | H5 | Cool temperate Dry | 21 | 0.0804 | 0.0046 | -1.8841 | -1.6637 |
| | ESP00212 | 42.2512 | -3.0268 | 1102 | J5 | Cool temperate Moist | 22 | 0.0921 | 0.0053 | -1.4279 | -1.2130 |
| | ESP00275 | 43.1331 | -6.3185 | 923 | J5 | Cool temperate Moist | 19 | 0.0965 | 0.0052 | -1.5068 | NA |
| | ESP00342 | 42.7164 | 0.9001 | 1294 | G13 | Cold Mesic | 24 | 0.0862 | 0.0049 | -1.5420 | -1.4869 |
| | IRL00016 | 52.6108 | -7.3933 | 193 | J3 | Cool temperate Moist | 21 | 0.0907 | 0.0052 | -2.2301 | NA |
| | ROU00268 | 47.5792 | 26.7540 | 165 | H9 | Cool temperate Dry | 16 | 0.1321 | 0.0070 | -0.9302 | -0.9657 |
| | ROU00279 | 45.0521 | 21.7783 | 786 | H5 | Cool temperate Dry | 16 | 0.0931 | 0.0050 | -1.2057 | -1.0912 |
| *Malus sylvestris* | DEU00129 | 48.7319 | 10.9053 | 406 | H5 | Cool temperate Dry | 20 | 0.1143 | 0.0042 | -1.8476 | -1.7392 |
| | DEU00130 | 48.6683 | 10.8808 | 414 | H5 | Cool temperate Dry | 24 | 0.1190 | 0.0042 | -1.5427 | -1.3769 |
| | DEU00159 | 52.8875 | 13.6581 | 76 | H5 | Cool temperate Dry | 21 | 0.0985 | 0.0035 | -1.7236 | -1.4945 |
| | DNK00002 | 54.9616 | 9.4536 | 67 | G13 | Cold Mesic | 16 | 0.1109 | 0.0037 | -1.7086 | -1.7381 |

| | | | | | | | | | | |
|---|---|---|---|---|---|---|---|---|---|---|
| | DNK00028 | 55.0538 | 14.7982 | 16 | G13 | Cold Mesic | 17 | 0.1044 | 0.0038 | -1.1842 | -1.1602 |
| | DNK00031 | 55.2787 | 14.7729 | 65 | G13 | Cold Mesic | 22 | 0.1174 | 0.0041 | -1.3571 | -1.2276 |
| | DNK00056 | 54.9872 | 12.5326 | 95 | G13 | Cold Mesic | 21 | 0.1150 | 0.0039 | -1.2566 | -1.1633 |
| | DNK00059 | 55.0485 | 12.2556 | 10 | G13 | Cold Mesic | 20 | 0.1005 | 0.0034 | -2.6198 | -2.4629 |
| | DNK00076 | 55.7340 | 10.8958 | 32 | G13 | Cold Mesic | 19 | 0.0949 | 0.0033 | NA | NA |
| | ITA00042 | 39.9512 | 16.2208 | 1600 | G13 | Cold Mesic | 21 | 0.1174 | 0.0045 | -1.2051 | -1.0825 |
| *Picea abies* | DEU00103 | 47.8833 | 8.0333 | 1146 | E4 | Cold Wet | 25 | 0.0641 | 0.0038 | -1.1840 | -1.4185 |
| | DEU00152 | 50.4497 | 12.5447 | 804 | G8 | Cold Mesic | 25 | 0.0660 | 0.0039 | -2.0121 | -1.7071 |
| | FRA00092 | 44.3353 | 6.4858 | 1879 | G8 | Cold Mesic | 21 | 0.0591 | 0.0036 | -1.3229 | -1.1372 |
| | ITA00014 | 44.1137 | 10.6680 | 1630 | G8 | Cold Mesic | 23 | 0.0612 | 0.0036 | -1.6989 | -1.4498 |
| | ITA00260 | 44.3680 | 10.0877 | 1450 | G13 | Cold Mesic | 15 | 0.0594 | 0.0032 | -1.3913 | -1.1409 |
| | ROU00058 | 45.5833 | 22.5000 | 531 | H9 | Cool temperate Dry | 24 | 0.0688 | 0.0043 | -1.0377 | -1.0824 |
| | ROU00415 | 47.3305 | 25.3738 | 1072 | G12 | Cold Mesic | 16 | 0.0684 | 0.0037 | -1.6713 | -4.6723 |
| | SVN00002 | 45.7283 | 14.4492 | 1200 | J1 | Cool temperate Moist | 24 | 0.0645 | 0.0038 | -1.3275 | -1.1963 |
| | SVN00024 | 46.3508 | 13.9362 | 1350 | G8 | Cold Mesic | 20 | 0.0652 | 0.0038 | -1.9008 | -1.7638 |
| *Pinus halepensis* | ESP00057 | 36.8499 | -4.8775 | 649 | K10 | Warm temperate Mesic | 22 | 0.0607 | 0.0011 | -1.1079 | -1.3915 |
| | ESP00091 | 39.1189 | -0.3874 | 112 | L4 | Warm temperate Xeric | 24 | 0.0587 | 0.0011 | -0.5412 | -0.5322 |
| | ESP00094 | 39.1480 | 2.9533 | 58 | L3 | Warm temperate Xeric | 21 | 0.0556 | 0.0011 | -2.3018 | -2.1722 |
| | ESP00166 | 40.7327 | -0.1241 | 960 | I4 | Cool temperate Xeric | 15 | 0.0566 | 0.0010 | -1.5675 | -2.1223 |
| | ESP00377 | 41.9655 | -0.8846 | 471 | K4 | Warm temperate Mesic | 22 | 0.0551 | 0.0010 | -0.7281 | -0.6927 |
| | ITA00046 | 40.4913 | 16.9711 | 2 | L3 | Warm temperate Xeric | 25 | 0.1371 | 0.0026 | -1.6321 | -1.6787 |
| | ITA00075 | 42.5682 | 12.7654 | 444 | K5 | Warm temperate Mesic | 15 | 0.0544 | 0.0009 | -0.8999 | -0.8508 |
| | ITA00076 | 42.4429 | 12.5547 | 100 | K5 | Warm temperate Mesic | 25 | 0.0597 | 0.0012 | -0.4933 | -0.4671 |
| *Pinus nigra* | AUT00077 | 46.4625 | 14.4858 | 1066 | G8 | Cold Mesic | 24 | 0.0590 | 0.0036 | -2.4633 | NA |
| | AUT00096 | 46.5861 | 13.7425 | 1257 | G8 | Cold Mesic | 22 | 0.0618 | 0.0036 | -1.5349 | -1.8319 |
| | AUT00143 | 47.7403 | 15.8067 | 593 | G13 | Cold Mesic | 19 | 0.0597 | 0.0032 | -2.3061 | -1.5953 |
| | ITA00166 | 37.7706 | 14.9744 | 1496 | H5 | Cool temperate Dry | 23 | 0.0629 | 0.0036 | -2.1963 | -1.4616 |
| | ITA00240 | 41.7560 | 13.9097 | 1850 | G13 | Cold Mesic | 15 | 0.0608 | 0.0032 | -1.4965 | -1.6056 |
| | ROU00212 | 44.8828 | 22.4541 | 850 | G13 | Cold Mesic | 21 | 0.0614 | 0.0033 | -0.9794 | -0.9515 |
| | TUR00104 | 39.3333 | 29.0503 | 1309 | J3 | Cool temperate Moist | 21 | 0.0636 | 0.0035 | -2.0899 | NA |
| | TUR00105 | 38.9397 | 29.8531 | 1370 | H9 | Cool temperate Dry | 25 | 0.0641 | 0.0039 | -1.7378 | NA |

| | | | | | | | | | | |
|---|---|---|---|---|---|---|---|---|---|---|
| | TUR00106 | 37.0722 | 31.4736 | 995 | K5 | Warm temperate Mesic | 25 | 0.0650 | 0.0036 | -1.1696 | -1.0189 |
| | TUR00215 | 40.4292 | 32.0222 | 1753 | G12 | Cold Mesic | 21 | 0.0626 | 0.0034 | -1.8636 | NA |
| | TUR00219 | 39.6861 | 32.9189 | 1267 | I2 | Cool temperate Xeric | 23 | 0.0633 | 0.0035 | NA | NA |
| *Pinus pinaster* | ESP00050 | 36.5654 | -5.4013 | 536 | K10 | Warm temperate Mesic | 24 | 0.2903 | NA | -1.4939 | -1.3398 |
| | ESP00083 | 38.4165 | -4.2541 | 871 | K9 | Warm temperate Mesic | 25 | 0.2342 | NA | -0.6440 | -0.6686 |
| | ESP00089 | 38.9698 | -0.3602 | 439 | L1 | Warm temperate Xeric | 25 | 0.3091 | NA | NA | NA |
| | ESP00112 | 40.0297 | -0.6436 | 1175 | J5 | Cool temperate Moist | 23 | 0.2877 | NA | -0.7537 | -0.7487 |
| | ESP00120 | 40.0004 | -5.6229 | 272 | L1 | Warm temperate Xeric | 25 | 0.2596 | NA | -0.7473 | -0.6216 |
| | ESP00124 | 40.2442 | -0.3556 | 1326 | J5 | Cool temperate Moist | 25 | 0.2744 | NA | -1.2890 | -1.2650 |
| | ESP00128 | 40.3312 | -4.3511 | 940 | I5 | Cool temperate Xeric | 23 | 0.2806 | NA | -0.7646 | -0.7564 |
| | ESP00156 | 40.6620 | -4.1273 | 1093 | I4 | Cool temperate Xeric | 21 | 0.2836 | NA | -1.2316 | -1.6969 |
| | ESP00186 | 41.0000 | -4.0000 | 825 | J5 | Cool temperate Moist | 16 | 0.2856 | NA | NA | NA |
| | FRA00048 | 44.0491 | -1.3024 | 29 | K7 | Warm temperate Mesic | 25 | 0.2543 | NA | -2.6874 | -1.4074 |
| | FRA00051 | 44.9635 | -1.1650 | 22 | K1 | Warm temperate Mesic | 25 | 0.2724 | NA | -1.8398 | -1.7115 |
| | FRA00105 | 43.0819 | 2.8846 | 40 | K5 | Warm temperate Mesic | 25 | 0.2485 | NA | -0.8926 | -0.7770 |
| | ITA00019 | 43.1262 | 11.2539 | 440 | K5 | Warm temperate Mesic | 25 | 0.2170 | NA | -1.8665 | -1.7087 |
| | ITA00267 | 43.8232 | 7.7077 | 850 | K1 | Warm temperate Mesic | 25 | 0.2316 | NA | -1.5927 | -1.1949 |
| *Pinus pinea* | ITA00005 | 43.2817 | 10.5104 | 15 | K10 | Warm temperate Mesic | 25 | 0.1415 | NA | -1.5637 | -2.0217 |
| | ITA00105 | 43.7106 | 10.3113 | 12 | K10 | Warm temperate Mesic | 25 | 0.1729 | NA | -0.9795 | -0.9010 |
| | ITA00117 | 42.9030 | 10.7798 | 1 | K10 | Warm temperate Mesic | 25 | 0.1873 | NA | -0.8332 | -0.7706 |
| | ITA00122 | 42.4214 | 11.2440 | 14 | K10 | Warm temperate Mesic | 25 | 0.2652 | NA | -2.1570 | -1.7687 |
| | TUR00031 | 37.3831 | 27.9278 | 670 | K6 | Warm temperate Mesic | 25 | 0.0738 | NA | -1.2280 | -1.4042 |
| | TUR00043 | 41.2078 | 41.7894 | 487 | K1 | Warm temperate Mesic | 19 | 0.1876 | NA | -0.9698 | -0.9686 |
| *Pinus sylvestris* | AUT00032 | 46.6500 | 13.6967 | 785 | J1 | Cool temperate Moist | 24 | 0.3127 | NA | -2.4840 | NA |
| | DEU00011 | 52.9747 | 13.6711 | 79 | H5 | Cool temperate Dry | 26 | 0.3167 | NA | -3.8075 | -1.7658 |
| | ESP00113 | 40.1273 | -1.0085 | 1659 | H5 | Cool temperate Dry | 25 | 0.2887 | NA | -1.7391 | -2.5572 |
| | ESP00135 | 40.4142 | -0.6911 | 1665 | H5 | Cool temperate Dry | 25 | 0.2918 | NA | -1.1792 | -1.7788 |
| | ESP00170 | 40.9949 | -3.8234 | 1797 | G12 | Cold Mesic | 24 | 0.2927 | NA | -1.8923 | -1.7033 |
| | ESP00393 | 37.0821 | -3.4678 | 1750 | J5 | Cool temperate Moist | 25 | 0.2783 | NA | -0.6109 | -0.7175 |
| | FIN00001 | 61.8611 | 29.3817 | 72 | G9 | Cold Mesic | 25 | 0.3206 | NA | -2.2868 | -2.6482 |
| | FRA00097 | 43.3500 | 5.8650 | 637 | K1 | Warm temperate Mesic | 24 | 0.2975 | NA | -1.0547 | -0.8232 |

| | | | | | | | | | | |
|---|---|---|---|---|---|---|---|---|---|---|
| | FRA00101 | 45.4021 | 3.6967 | 657 | J3 | Cool temperate Moist | 21 | 0.3057 | NA | -2.2182 | -1.2617 |
| | GBR00001 | 57.6047 | -5.3119 | 65 | J1 | Cool temperate Moist | 25 | 0.3124 | NA | -1.9044 | -1.3097 |
| | ITA00155 | 44.5400 | 10.5317 | 673 | J5 | Cool temperate Moist | 25 | 0.2657 | NA | -0.4747 | -0.5025 |
| | ITA00198 | 46.6167 | 12.1659 | 896 | F7 | Extremely Cold Mesic | 25 | 0.3078 | NA | -0.7408 | -0.8451 |
| | ROU00415 | 47.3305 | 25.3738 | 1072 | G12 | Cold Mesic | 25 | 0.2901 | NA | -1.6713 | -4.6723 |
| | TUR00027 | 40.7917 | 31.5500 | 1187 | H9 | Cool temperate Dry | 25 | 0.3032 | NA | -1.6085 | NA |
| | TUR00179 | 38.7281 | 36.2264 | 1818 | H2 | Cool temperate Dry | 24 | 0.2950 | NA | NA | NA |
| *Populus alba* | ITA00045 | 45.2092 | 9.0583 | 62 | K3 | Warm temperate Mesic | 18 | 0.1366 | NA | -0.6992 | -0.6418 |
| | ROU00189 | 43.9997 | 26.2133 | 22 | I4 | Cool temperate Xeric | 20 | 0.1531 | NA | -0.6873 | -0.7425 |
| | ROU00495 | 45.4014 | 27.7053 | 9 | I4 | Cool temperate Xeric | 25 | 0.1434 | NA | -0.2849 | -0.3096 |
| | SVK00124 | 47.7781 | 18.5403 | 111 | I4 | Cool temperate Xeric | 18 | 0.1406 | NA | -1.3018 | -1.1658 |
| *Populus nigra* | AUT00284 | 48.1335 | 16.6194 | 154 | J5 | Cool temperate Moist | 23 | 0.2579 | NA | -1.1368 | -1.2056 |
| | DEU00140 | 48.0483 | 12.7958 | 377 | J3 | Cool temperate Moist | 24 | 0.2629 | NA | -0.9547 | -1.4107 |
| | ESP00072 | 38.2400 | -1.4791 | 175 | L4 | Warm temperate Xeric | 17 | 0.1691 | NA | NA | NA |
| | ESP00073 | 38.2792 | -1.7327 | 285 | L4 | Warm temperate Xeric | 25 | 0.1781 | NA | NA | NA |
| | ESP00395 | 41.5841 | -0.7626 | 180 | K9 | Warm temperate Mesic | 24 | 0.2845 | NA | NA | NA |
| | FRA00073 | 44.7495 | 4.9160 | 138 | K1 | Warm temperate Mesic | 25 | 0.3180 | NA | -0.4877 | -0.4396 |
| | FRA00074 | 46.4361 | 3.3328 | 214 | J5 | Cool temperate Moist | 24 | 0.3131 | NA | -0.7459 | -0.7351 |
| | FRA00096 | 46.4019 | 6.5173 | 375 | J5 | Cool temperate Moist | 25 | 0.3147 | NA | -2.1065 | -1.6357 |
| | FRA00102 | 44.8971 | 3.9154 | 830 | H5 | Cool temperate Dry | 25 | 0.2735 | NA | -0.7658 | -0.6110 |
| | ITA00045 | 45.2092 | 9.0583 | 62 | K3 | Warm temperate Mesic | 16 | 0.2984 | NA | -0.6992 | -0.6418 |
| | ROU00189 | 43.9997 | 26.2133 | 22 | I4 | Cool temperate Xeric | 23 | 0.2561 | NA | -0.6873 | -0.7425 |
| | ROU00337 | 43.7052 | 24.7453 | 30 | I4 | Cool temperate Xeric | 25 | 0.2596 | NA | -0.5288 | -0.5994 |
| | SVN00043 | 46.6061 | 16.1408 | 195 | J5 | Cool temperate Moist | 25 | 0.2713 | NA | -0.8367 | -1.1956 |
| *Prunus avium* | BEL00006 | 50.7531 | 4.0388 | 50 | J5 | Cool temperate Moist | 25 | 0.1405 | 0.0015 | -1.1515 | -1.0686 |
| | BEL00007 | 50.8859 | 4.6308 | 76 | J5 | Cool temperate Moist | 24 | 0.1383 | 0.0016 | -1.6593 | -1.4100 |
| | BGR00002 | 43.2573 | 26.8525 | 612 | H9 | Cool temperate Dry | 23 | 0.1908 | 0.0023 | -0.8047 | -0.7303 |
| | ESP00082 | 38.4334 | -4.2556 | 1045 | K4 | Warm temperate Mesic | 24 | 0.1358 | 0.0016 | -0.6440 | -0.6686 |
| | ESP00219 | 42.0000 | -7.0000 | 397 | J3 | Cool temperate Moist | 23 | 0.1497 | 0.0017 | -1.6713 | -1.8542 |
| | NLD00003 | 51.0881 | 5.8644 | 27 | J5 | Cool temperate Moist | 19 | 0.1373 | 0.0016 | -1.4328 | -1.1914 |
| | TUR00228 | 41.0914 | 31.6478 | 626 | I4 | Cool temperate Xeric | 16 | 0.1532 | 0.0018 | -0.9569 | -1.0238 |

| | | | | | | | | | | | |
|---|---|---|---|---|---|---|---|---|---|---|---|
| *Quercus ilex* | ESP00053 | 36.7457 | -5.3610 | 1135 | K5 | Warm temperate Mesic | 24 | 0.0528 | 0.0055 | -0.3817 | -0.5595 |
| | ESP00058 | 37.0892 | -2.7352 | 1211 | K4 | Warm temperate Mesic | 24 | 0.0532 | 0.0056 | NA | NA |
| | ESP00061 | 37.4244 | -4.3003 | 664 | L1 | Warm temperate Xeric | 22 | 0.0521 | 0.0050 | -1.1486 | -1.4328 |
| | ESP00140 | 40.4056 | -2.5640 | 904 | I5 | Cool temperate Xeric | 25 | 0.0527 | 0.0053 | -0.5814 | -0.5515 |
| | ESP00152 | 40.6293 | -1.4687 | 1354 | H9 | Cool temperate Dry | 20 | 0.0528 | 0.0049 | -0.7787 | -0.7418 |
| | ESP00155 | 40.6032 | -3.6488 | 642 | K4 | Warm temperate Mesic | 22 | 0.0527 | 0.0051 | -0.5511 | -0.6116 |
| | ESP00221 | 42.0000 | -2.0000 | 950 | I5 | Cool temperate Xeric | 15 | 0.0556 | 0.0051 | -2.5948 | -2.3074 |
| | ESP00300 | 41.3299 | 1.0463 | 975 | J5 | Cool temperate Moist | 23 | 0.0547 | 0.0055 | -2.0687 | -2.5454 |
| | ITA00043 | 40.8203 | 14.4225 | 1033 | K5 | Warm temperate Mesic | 16 | 0.0506 | 0.0051 | -1.1525 | -0.8654 |
| | ITA00105 | 43.7106 | 10.3113 | 12 | K10 | Warm temperate Mesic | 16 | 0.0490 | 0.0046 | -0.9795 | -0.9010 |
| | SVN00059 | 45.9600 | 13.7198 | 208.8 | J4 | Cool temperate Moist | 20 | 0.0453 | 0.0045 | -1.0842 | -1.2643 |
| *Quercus petraea* | AUT00006 | 47.1142 | 16.3781 | 308 | H9 | Cool temperate Dry | 20 | 0.0640 | 0.0045 | -1.1223 | -1.1543 |
| | DEU00145 | 49.8533 | 9.3667 | 452 | H5 | Cool temperate Dry | 18 | 0.0633 | 0.0042 | -1.4924 | -1.7474 |
| | ESP00274 | 43.1656 | -6.3376 | 831 | J5 | Cool temperate Moist | 16 | 0.0654 | 0.0041 | -1.8776 | -1.7108 |
| | FRA00052 | 42.8992 | 0.4278 | 1144 | G13 | Cold Mesic | 24 | 0.0617 | 0.0042 | -1.2487 | -1.5493 |
| | ROU00452 | 45.1973 | 28.2830 | 393 | H9 | Cool temperate Dry | 18 | 0.0641 | 0.0040 | -0.6875 | -0.5953 |
| | SVN00010 | 45.4792 | 15.2631 | 298 | J4 | Cool temperate Moist | 24 | 0.0631 | 0.0041 | -1.2881 | -1.8304 |
| | SVN00032 | 46.6622 | 16.3895 | 190 | J5 | Cool temperate Moist | 20 | 0.0633 | 0.0042 | -1.1311 | -1.1166 |
| | TUR00024 | 40.6044 | 30.8617 | 739 | I4 | Cool temperate Xeric | 17 | 0.0620 | 0.0040 | -1.0513 | -1.0592 |
| | TUR00114 | 41.0722 | 32.0814 | 910 | J5 | Cool temperate Moist | 18 | 0.0622 | 0.0040 | -0.9260 | -0.8500 |
| *Quercus pubescens* | BIH00040 | 43.4354 | 17.3852 | 599 | J4 | Cool temperate Moist | 22 | 0.0789 | 0.0044 | -0.7979 | -0.7333 |
| | HUN00008 | 47.6115 | 19.4212 | 262 | J5 | Cool temperate Moist | 17 | 0.0799 | 0.0044 | -0.8447 | -1.0173 |
| | HUN00010 | 47.3232 | 17.7655 | 454 | H9 | Cool temperate Dry | 22 | 0.0802 | 0.0045 | -1.0082 | -0.9548 |
| | SVN00040 | 45.5892 | 13.7289 | 58 | K7 | Warm temperate Mesic | 24 | 0.0793 | 0.0048 | -1.5067 | -1.5290 |
| *Quercus robur* | AUT00272 | 47.3144 | 11.6056 | 605 | G13 | Cold Mesic | 15 | 0.0746 | 0.0036 | -1.8812 | NA |
| | ESP00242 | 42.9319 | -2.8808 | 590 | K1 | Warm temperate Mesic | 22 | 0.0825 | 0.0044 | -1.5798 | -1.5136 |
| | ITA00011 | 43.7449 | 10.7190 | 100 | K6 | Warm temperate Mesic | 20 | 0.0759 | 0.0040 | -0.8328 | -0.8307 |
| | ITA00258 | 40.1631 | 16.6863 | 15 | L3 | Warm temperate Xeric | 19 | 0.0716 | 0.0038 | -1.2793 | -1.2329 |
| | ROU00013 | 47.5076 | 26.7564 | 378 | H5 | Cool temperate Dry | 22 | 0.0760 | 0.0040 | -1.0069 | -0.9737 |
| | ROU00269 | 47.8634 | 22.9353 | 129 | J5 | Cool temperate Moist | 16 | 0.0773 | 0.0039 | -0.7992 | -0.7781 |
| | SVN00009 | 46.4956 | 16.5233 | 173 | J5 | Cool temperate Moist | 18 | 0.0769 | 0.0039 | -1.1450 | -2.3331 |

| | | | | | | | | | | |
|---|---|---|---|---|---|---|---|---|---|---|
| | SVN00011 | 45.8636 | 15.4381 | 158 | J6 | Cool temperate Moist | 23 | 0.0764 | 0.0041 | -1.0112 | -0.8918 |
| | ITA00105 | 43.7106 | 10.3113 | 12 | K10 | Warm temperate Mesic | 23 | 0.0748 | 0.0041 | -0.9795 | -0.9010 |
| *Quercus suber* | ESP00046 | 36.3185 | -5.4832 | 182 | L3 | Warm temperate Xeric | 24 | 0.0997 | 0.0032 | -0.8244 | -0.8195 |
| | ESP00059 | 37.2119 | -6.3807 | 30 | L6 | Warm temperate Xeric | 25 | 0.0972 | 0.0030 | -0.6056 | -0.5918 |
| | ESP00080 | 38.4589 | -4.3420 | 851 | K9 | Warm temperate Mesic | 25 | 0.0998 | 0.0030 | -1.4139 | -1.3342 |
| | ESP00084 | 38.4307 | -6.9037 | 443 | L1 | Warm temperate Xeric | 24 | 0.0938 | 0.0028 | -0.5758 | -0.6167 |
| | ESP00096 | 39.1975 | -7.1127 | 333 | L3 | Warm temperate Xeric | 24 | 0.0934 | 0.0028 | -0.6753 | -0.7275 |
| | ESP00099 | 39.4193 | -5.2977 | 642 | K9 | Warm temperate Mesic | 25 | 0.0944 | 0.0027 | -0.1494 | -0.2516 |
| | ESP00163 | 40.6021 | -6.4124 | 827 | K1 | Warm temperate Mesic | 24 | 0.0928 | 0.0029 | -0.6955 | -0.8843 |
| | ESP00183 | 41.1777 | -5.7425 | 882 | I5 | Cool temperate Xeric | 25 | 0.0926 | 0.0032 | NA | NA |
| | ESP00218 | 42.0000 | -7.0000 | 394 | J3 | Cool temperate Moist | 25 | 0.0897 | 0.0031 | -1.5553 | -1.7395 |
| | ESP00270 | 43.1403 | -4.6162 | 678 | J5 | Cool temperate Moist | 25 | 0.0871 | 0.0030 | -0.8632 | -0.9004 |
| | ESP00288 | 43.2617 | -6.8294 | 308 | K5 | Warm temperate Mesic | 25 | 0.0828 | 0.0027 | -1.7064 | -1.8054 |
| | ESP00358 | 42.3674 | 2.7886 | 219 | K10 | Warm temperate Mesic | 25 | 0.0919 | 0.0028 | -1.1020 | -1.1302 |
| | ESP00382 | 41.8600 | 2.5694 | 379 | K5 | Warm temperate Mesic | 25 | 0.0919 | 0.0027 | -1.7166 | -2.4004 |
| | ESP00394 | 41.5044 | -1.6408 | 842 | I4 | Cool temperate Xeric | 25 | 0.0883 | 0.0026 | -0.9483 | -0.8759 |
| | ITA00268 | 42.4239 | 11.9066 | 187 | K10 | Warm temperate Mesic | 25 | 0.1000 | 0.0031 | -0.5572 | -0.5734 |
| *Taxus baccata* | AUT00049 | 46.5014 | 14.6028 | 1056 | G8 | Cold Mesic | 15 | 0.1693 | 0.0030 | -2.3949 | -1.5336 |
| | DEU00147 | 47.8581 | 11.0494 | 634 | G13 | Cold Mesic | 21 | 0.1943 | 0.0033 | -1.9887 | NA |
| | ESP00103 | 39.5608 | -4.5867 | 937 | K4 | Warm temperate Mesic | 18 | 0.1378 | 0.0025 | -1.2193 | -1.0693 |
| | ESP00340 | 42.6683 | 0.1214 | 1975 | F12 | Extremely Cold Mesic | 24 | 0.1769 | 0.0031 | -3.8429 | NA |
| | GBR00016 | NA | NA | 15 | J1 | Cool temperate Moist | 24 | 0.1890 | 0.0035 | -2.5432 | -1.8430 |
| | ITA00023 | 41.8073 | 15.9856 | 762 | K1 | Warm temperate Mesic | 24 | 0.1846 | 0.0035 | -1.4785 | -1.4182 |
| | ITA00269 | 40.4223 | 8.9961 | 1000 | J5 | Cool temperate Moist | 18 | 0.1537 | 0.0025 | -1.5368 | -1.2173 |
| | NLD00005 | 51.9661 | 6.7892 | 40 | J3 | Cool temperate Moist | 21 | 0.1728 | 0.0029 | -1.2098 | -1.3064 |
| | TUR00224 | 41.7753 | 27.6472 | 737 | J5 | Cool temperate Moist | 22 | 0.1853 | 0.0031 | -1.1891 | -1.0067 |
| | TUR00283 | 38.4525 | 31.2383 | 1444 | H9 | Cool temperate Dry | 18 | 0.1779 | 0.0032 | -0.9392 | -0.8290 |
| *Torminalis glaberrima* | AUT00154 | 47.8894 | 16.1128 | 514 | H5 | Cool temperate Dry | 23 | 0.1567 | 0.0027 | -2.0955 | -1.5146 |
| | BGR00003 | 43.0467 | 26.8157 | 477 | J5 | Cool temperate Moist | 22 | 0.1636 | 0.0028 | -0.8047 | -0.7303 |
| | BIH00043 | 44.1841 | 18.1023 | 754 | J3 | Cool temperate Moist | 24 | 0.1471 | 0.0025 | -0.7904 | -0.6985 |
| | CZE00004 | 49.9417 | 14.1831 | 356 | H5 | Cool temperate Dry | 19 | 0.1415 | 0.0024 | -0.8170 | -0.7724 |

| | | | | | | | | | | | |
|---|---|---|---|---|---|---|---|---|---|---|---|
| | DEU00012 | 52.9747 | 14.1025 | 47 | H9 | Cool temperate Dry | 25 | 0.1050 | 0.0019 | -1.4029 | -1.5214 |
| | DEU00024 | 50.9561 | 11.5303 | 306 | H5 | Cool temperate Dry | 22 | 0.1381 | 0.0024 | -1.4156 | -1.6033 |
| | DEU00097 | 48.9117 | 9.0894 | 250 | J5 | Cool temperate Moist | 23 | 0.1378 | 0.0024 | -0.9856 | -0.9249 |
| | DNK00059 | 55.0485 | 12.2556 | 8 | G13 | Cold Mesic | 25 | 0.1164 | 0.0021 | -2.6198 | -2.4629 |
| | SVN00017 | 45.6667 | 14.9333 | 496 | J4 | Cool temperate Moist | 23 | 0.1455 | 0.0025 | -1.2991 | -1.3874 |
| | SVN00039 | 45.5892 | 13.7289 | 58 | K7 | Warm temperate Mesic | 21 | 0.1247 | 0.0022 | -1.5067 | -1.5290 |

**Table S2:** Genetically characterised samples and populations (GCUs) excluded from the final dataset compared to Pinosio et al. (2026). The table includes the species, EUFGIS code of the GCU (www.eufgis.org), reason for removal, individuals removed, and curation stage at which the samples were removed.

| Species | GCU (EUFGIS) | Reason for removal | Removed individuals (sample IDs) | Removed at stage |
| --- | --- | --- | --- | --- |
| *Abies alba* | AUT00179 | samples with >30% missing data (3x) | AUT00179-015, AUT00179-023, AUT00179-024 | V1 → V3 |
| | AUT00215 | samples with >30% missing data (2x) | AUT00215-013, AUT00215-020 | V1 → V3 |
| | DEU00114 | samples with >30% missing data (9x) | DEU00114-004, DEU00114-011, DEU00114-014, DEU00114-015, DEU00114-017, DEU00114-018, DEU00114-023, DEU00114-024, DEU00114-025 | V1 → V3 |
| | ESP00339 | samples with >30% missing data | WHOLE GCU (filtering to 30% missing data resulted in < 15 remaining individuals) | V1 → V3 |
| | FRA00004 | samples with >30% missing data | WHOLE GCU (filtering to 30% missing data resulted in < 15 remaining individuals) | V1 → V3 |
| | FRA00006 | samples with >30% missing data | WHOLE GCU (filtering to 30% missing data resulted in < 15 remaining individuals) | V1 → V3 |

| | | | |
|---|---|---|---|
| FRA00019 | samples with >30% missing data | WHOLE GCU (filtering to 30% missing data resulted in < 15 remaining individuals) | V1 → V3 |
| ITA00029 | samples with >30% missing data (8x) | ITA00029-001, ITA00029-004, ITA00029-005, ITA00029-006, ITA00029-010, ITA00029-011, ITA00029-013, ITA00029-021 | V1 → V3 |
| ITA00069 | samples with >30% missing data | WHOLE GCU (filtering to 30% missing data resulted in < 15 remaining individuals) | V1 → V3 |
| ITA00217 | samples with >30% missing data | WHOLE GCU (filtering to 30% missing data resulted in < 15 remaining individuals) | V1 → V3 |
| ITA00260 | sample with >30% missing data (1x) | ITA00260-003 | V1 → V3 |
| ITA00271 | samples with >30% missing data (4x) | ITA00271-003, ITA00271-004, ITA00271-012, ITA00271-020 | V1 → V3 |
| ROU00104 | samples with >30% missing data (5x) | ROU00104-007, ROU00104-009, ROU00104-017, ROU00104-023, ROU00104-025 | V1 → V3 |
| ROU00358 | sample with >30% missing data (1x) | ROU00358-024 | V1 → V3 |
| ROU00389 | samples with >30% missing data (2x) | ROU00389-014, ROU00389-021 | V1 → V3 |

| | | | | |
|---|---|---|---|---|
| | ROU00477 | samples with >30% missing data | WHOLE GCU (filtering to 30% missing data resulted in < 15 remaining individuals) | V1 → V3 |
| *Betula pendula* | ESP00199 | hybrids with *Betula pubescens / Betula nana* | WHOLE GCU | V1 → V2 |
| | ESP00337 | samples with >30% missing data (3x) | ESP00337-010, ESP00337-016, ESP00337-024 | V2 → V3 |
| | ESP00102 | hybrids with *Betula pubescens / Betula nana* | WHOLE GCU | V1 → V2 |
| | FIN00015 | hybrids with *Betula pubescens / Betula nana* (2x), samples with >30% missing data | WHOLE GCU (filtering to 30% missing data resulted in < 15 remaining individuals) | V1 → V2, V2 → V3 |
| | FIN00020 | hybrids with *Betula pubescens / Betula nana* (2x), samples with >30% missing data (5x) | FIN00020-005, FIN00020-015, FIN00020-003, FIN00020-006, FIN00020-016, FIN00020-018, FIN00020-021 | V1 → V2, V2 → V3 |
| | FIN00044 | hybrids with *Betula pubescens / Betula nana* (1x), samples with >30% missing data | WHOLE GCU (filtering to 30% missing data resulted in < 15 remaining individuals) | V1 → V2, V2 → V3 |
| | GBR00016 | samples with >30% missing data | WHOLE GCU (filtering to 30% missing data resulted in < 15 remaining individuals) | V2 → V3 |

| | | | | |
|---|---|---|---|---|
| | GBR00014 | hybrids with *Betula pubescens / Betula nana* (1x), samples with >30% missing data (5x) | GBR00014-013, GBR00014-002, GBR00014-005, GBR00014-007, GBR00014-024, GBR00014-025 | V1 → V2, V2 → V3 |
| | IRL00017 | hybrids with *Betula pubescens / Betula nana* | WHOLE GCU | V1 → V2 |
| | ITA00248 | hybrids with *Betula pubescens / Betula nana* (1x), samples with >30% missing data | WHOLE GCU (filtering to 30% missing data resulted in < 15 remaining individuals) | V1 → V2, V2 → V3 |
| | LUX00021 | hybrids with *Betula pubescens / Betula nana* (1x), samples with >30% missing data | WHOLE GCU (filtering to 30% missing data resulted in < 15 remaining individuals) | V1 → V2, V2 → V3 |
| | NLD00013 | hybrids with *Betula pubescens / Betula nana* (1x) | NLD00013-006 | V1 → V2 |
| | SWE00093 | hybrids with *Betula pubescens / Betula nana* (2x), samples with >30% missing data (1x) | SWE00093-016, SWE00093-022, SWE00093-017 | V1 → V2, V2 → V3 |
| *Castanea sativa* | AUT00079 | samples with >30% missing data (3x) | AUT00079-010, AUT00079-014, AUT00079-019 | V1 → V3 |
| | ESP00069 | samples with >30% missing data (2x) | ESP00069-014, ESP00069-018 | V1 → V3 |

| | | | |
|---|---|---|---|
| ESP00087 | sample with >30% missing data (1x) | ESP00087-003 | V1 → V3 |
| ESP00287 | samples with >30% missing data (8x) | ESP00287-002, ESP00287-008, ESP00287-013, ESP00287-014, ESP00287-015, ESP00287-016, ESP00287-021, ESP00287-022 | V1 → V3 |
| ESP00379 | samples with >30% missing data (2x) | ESP00379-005, ESP00379-023 | V1 → V3 |
| ITA00274 | samples with >30% missing data | WHOLE GCU (filtering to 30% missing data resulted in < 15 remaining individuals) | V1 → V3 |
| ROU00146 | samples with >30% missing data (4x) | ROU00146-002, ROU00146-004, ROU00146-006, ROU00146-007 | V1 → V3 |
| TUR00057 | samples with >30% missing data (5x) | TUR00057-001, TUR00057-012, TUR00057-020, TUR00057-022, TUR00057-023 | V1 → V3 |
| TUR00075 | samples with >30% missing data | WHOLE GCU (filtering to 30% missing data resulted in < 15 remaining individuals) | V1 → V3 |
| TUR00100 | samples with >30% missing data | WHOLE GCU (filtering to 30% missing data resulted in < 15 remaining individuals) | V1 → V3 |
| TUR00125 | samples with >30% missing data | WHOLE GCU (filtering to 30% missing data resulted in < 15 remaining individuals) | V1 → V3 |

| | | | | |
|---|---|---|---|---|
| | TUR00218 | samples with >30% missing data (5x) | TUR00218-006, TUR00218-013, TUR00218-017, TUR00218-022, TUR00218-025 | V1 → V3 |
| | TUR00258 | samples with >30% missing data (3x) | TUR00258-013, TUR00258-016, TUR00258-017 | V1 → V3 |
| *Fagus sylvatica* | DEU00071 | samples with >30% missing data (6x) | DEU00071-005, DEU00071-006, DEU00071-007, DEU00071-011, DEU00071-016, DEU00071-019 | V2 → V3 |
| | ESP00179 | samples with >30% missing data (6x) | ESP00179-002, ESP00179-015, ESP00179-016, ESP00179-017, ESP00179-018, ESP00179-019 | V2 → V3 |
| | ESP00225 | samples with >30% missing data | WHOLE GCU (filtering to 30% missing data resulted in < 15 remaining individuals) | V2 → V3 |
| | ESP00263 | samples with >30% missing data (6x) | ESP00263-004, ESP00263-012, ESP00263-015, ESP00263-016, ESP00263-017, ESP00263-018 | V2 → V3 |
| | FRA00029 | samples with >30% missing data (5x) | FRA00029-004, FRA00029-014, FRA00029-019, FRA00029-020, FRA00029-022 | V2 → V3 |
| | FRA00045 | samples with >30% missing data | WHOLE GCU (filtering to 30% missing data resulted in < 15 remaining individuals) | V2 → V3 |
| | FRA00042 | samples with >30% missing data (9x) | FRA00042-002, FRA00042-008, FRA00042-010, FRA00042-011, FRA00042-017, FRA00042-019, FRA00042-020, FRA00042-021, FRA00042-024 | V2 → V3 |

| | | | | |
|---|---|---|---|---|
| | FRA00046 | samples with >30% missing data (6x) | FRA00046-007, FRA00046-008, FRA00046-009, FRA00046-015, FRA00046-016, FRA00046-018 | V2 → V3 |
| | ITA00178 | samples with >30% missing data (3x) | ITA00178-001, ITA00178-020, ITA00178-024 | V2 → V3 |
| | NOR00005 | samples with >30% missing data (2x) | NOR00005-001, NOR00005-030 | V2 → V3 |
| | ROU00467 | samples with >30% missing data (3x) | ROU00467-003, ROU00467-011, ROU00467-014 | V2 → V3 |
| | ROU00077 | samples with >30% missing data (2x) | ROU00077-003, ROU00077-004 | V2 → V3 |
| | SVN00047 | samples with >30% missing data | WHOLE GCU (filtering to 30% missing data resulted in < 15 remaining individuals) | V2 → V3 |
| | TUR00264 | species misidentification (actually *Fagus orientalis* GCU) | WHOLE GCU | V1 → V2 |
| *Fraxinus excelsior* | AUT00168 | samples with >30% missing data (3x) | AUT00168-012, AUT00168-014, AUT00168-024 | V2 → V3 |
| | DEU00004 | samples with >30% missing data | WHOLE GCU (filtering to 30% missing data resulted in < 15 remaining individuals) | V2 → V3 |
| | DEU00166 | samples with >30% missing data (4x) | DEU00166-005, DEU00166-014, DEU00166-019, DEU00166-025 | V2 → V3 |

| | | | |
|---|---|---|---|
| ESP00125 | samples with >30% missing data | WHOLE GCU (filtering to 30% missing data resulted in < 15 remaining individuals) | V2 → V3 |
| ESP00212 | samples with >30% missing data (3x) | ESP00212-009, ESP00212-016, ESP00212-024 | V2 → V3 |
| ESP00172 | samples with >30% missing data (2x) | ESP00172-022, ESP00172-024 | V2 → V3 |
| ESP00275 | samples with >30% missing data (4x) | ESP00275-004, ESP00275-005, ESP00275-013, ESP00275-014 | V2 → V3 |
| ESP00342 | samples with >30% missing data (1x) | ESP00342-009 | V2 → V3 |
| ESP00375 | species misidentification / hybridisation with *Fraxinus angustifolia* | WHOLE GCU | V1 → V2 |
| FIN00033 | samples with >30% missing data | WHOLE GCU (filtering to 30% missing data resulted in < 15 remaining individuals) | V2 → V3 |
| IRL00016 | samples with >30% missing data (2x) | IRL00016-001, IRL00016-002 | |
| ROU00268 | samples with >30% missing data (7x) | ROU00268-006, ROU00268-008, ROU00268-009, ROU00268-010, ROU00268-014, ROU00268-017, ROU00268-025 | V2 → V3 |

| | | | | |
|---|---|---|---|---|
| | ROU00279 | samples with >30% missing data (7x) | ROU00279-002, ROU00279-005, ROU00279-006, ROU00279-010, ROU00279-011, ROU00279-023, ROU00279-024 | V2 → V3 |
| | SVN00008 | samples with >30% missing data | WHOLE GCU (filtering to 30% missing data resulted in < 15 remaining individuals) | V2 → V3 |
| | SVN00033 | species misidentification/ hybridisation with *Fraxinus angustifolia* | WHOLE GCU | V1 → V2 |
| *Malus sylvestris* | DEU00129 | hybrids with *Malus domestica* (2x), samples with >30% missing data (2x) | DEU00129-017, DEU00129-025, DEU00129-018, DEU00129-022 | V1 → V2, V2 → V3 |
| | DNK00002 | hybrids with *Malus domestica* (4x), sample with >30% missing data (1x) | DNK00002-012, DNK00002-013, DNK00002-018, DNK00002-021, DNK00002-016 | V1 → V2, V2 → V3 |
| | DNK00010 | hybrids with *Malus domestica* (1x), samples with >30% missing data (17x) | WHOLE GCU (filtering to 30% missing data resulted in < 15 remaining individuals) | V1 → V2, V2 → V3 |
| | DNK00011 | hybrids with *Malus domestica* (1x), samples with >30% missing data (9x) | WHOLE GCU (filtering to 30% missing data resulted in < 15 remaining individuals) | V1 → V2, V2 → V3 |

| | | | |
|---|---|---|---|
| DNK00076 | hybrids with *Malus domestica* (2x), samples with >30% missing data (3x) | DNK00076-004, DNK00076-025, DNK00076-005, DNK00076-013, DNK00076-021 | V1 → V2, V2 → V3 |
| DNK00028 | hybrids with *Malus domestica* (4x), samples with >30% missing data (4x) | DNK00028-003, DNK00028-020, DNK00028-022, DNK00028-023, DNK00028-001, DNK00028-004, DNK00028-007, DNK00028-016 | V1 → V2, V2 → V3 |
| DNK00031 | hybrids with *Malus domestica* (3x) | DNK00031-004, DNK00031-005, DNK00031-025 | V1 → V2 |
| DNK00032 | hybrids with *Malus domestica* (4x), samples with missing data >30% (14x) | WHOLE GCU (filtering to 30% missing data resulted in < 15 remaining individuals) | V1 → V2, V2 → V3 |
| DNK00054 | GCU with < 15 individuals | WHOLE GCU (< 15 individuals) | V1 |
| DNK00056 | hybrids with *Malus domestica* (1x), samples with >30% missing data (3x) | DNK00056-018, DNK00056-015, DNK00056-016, DNK00056-019 | V1 → V2, V2 → V3 |
| DNK00059 | samples with >30% missing data (5x) | DNK00059-001, DNK00059-013, DNK00059-015, DNK00059-021, DNK00059-024 | V2 → V3 |
| DNK00074 | hybrids with *Malus domestica* (1x), samples with missing data >30% (24x) | WHOLE GCU (filtering to 30% missing data resulted in < 15 remaining individuals) | V1 → V2, V2 → V3 |

| | | | | |
|---|---|---|---|---|
| | DNK00075 | hybrids with *Malus domestica* (4x), samples with missing data >30% (19x) | WHOLE GCU (filtering to 30% missing data resulted in < 15 remaining individuals) | V1 → V2, V2 → V3 |
| | DEU00159 | samples with missing data >30% (4x) | DEU00159-010, DEU00159-014, DEU00159-023, DEU00159-025 | V2 → V3 |
| | DEU00130 | sample with >30% missing data (1x) | DEU00130-009 | V2 → V3 |
| *Picea abies* | AUT00032 | samples with >30% missing data | WHOLE GCU (filtering to 30% missing data resulted in < 15 remaining individuals) | V1 → V3 |
| | BIH00016 | samples with >30% missing data | WHOLE GCU (filtering to 30% missing data resulted in < 15 remaining individuals) | V1 → V3 |
| | FIN00010 | samples with >30% missing data | WHOLE GCU (filtering to 30% missing data resulted in < 15 remaining individuals) | V1 → V3 |
| | FIN00045 | samples with >30% missing data | WHOLE GCU (filtering to 30% missing data resulted in < 15 remaining individuals) | V1 → V3 |
| | FRA00092 | samples with >30% missing data (3x) | FRA00092-001, FRA00092-006, FRA00092-014 | V1 → V3 |
| | FRA00083 | samples with >30% missing data | WHOLE GCU (filtering to 30% missing data resulted in < 15 remaining individuals) | V1 → V3 |

| | | | | |
| --- | --- | --- | --- | --- |
| | ITA00014 | sample with >30% missing data (1x) | ITA00014-002 | V1 → V3 |
| | ITA00050 | samples with >30% missing data | WHOLE GCU (filtering to 30% missing data resulted in < 15 remaining individuals) | V1 → V3 |
| | LTU00120 | samples with >30% missing data | WHOLE GCU (filtering to 30% missing data resulted in < 15 remaining individuals) | V1 → V3 |
| | ROU00415 | samples with >30% missing data (9x) | ROU00415-106, ROU00415-107, ROU00415-113, ROU00415-114, ROU00415-116, ROU00415-119, ROU00415-121, ROU00415-122, ROU00415-123 | V1 → V3 |
| | SVN00002 | samples with >30% missing data (1x) | SVN00002-013 | V1 → V3 |
| | SVN00024 | samples with >30% missing data (5x) | SVN00024-014, SVN00024-015, SVN00024-017, SVN00024-018, SVN00024-019 | V1 → V3 |
| | ITA00260 | samples with >30% missing data (9x) | ITA00260-108, ITA00260-110, ITA00260-112, ITA00260-113, ITA00260-114, ITA00260-115, ITA00260-116, ITA00260-117, ITA00260-125 | V1 → V3 |
| *Pinus halepensis* | ESP00057 | samples with >30% missing data (2x) | ESP00057-024, ESP00057-025 | V1 → V3 |
| | ESP00377 | samples with >30% missing data (2x) | ESP00377-001, ESP00377-012 | V1 → V3 |

| | | | |
|---|---|---|---|
| ESP00094 | samples with >30% missing data (2x) | ESP00094-010, ESP00094-015 | V1 → V3 |
| ESP00106 | samples with >30% missing data | WHOLE GCU (filtering to 30% missing data resulted in < 15 remaining individuals) | V1 → V3 |
| ESP00166 | samples with >30% missing data (9x) | ESP00166-014, ESP00166-017, ESP00166-019, ESP00166-020, ESP00166-021, ESP00166-022, ESP00166-023, ESP00166-024, ESP00166-025 | V1 → V3 |
| ITA00025 | samples with >30% missing data | WHOLE GCU (filtering to 30% missing data resulted in < 15 remaining individuals) | V1 → V3 |
| ITA00027 | samples with >30% missing data | WHOLE GCU (filtering to 30% missing data resulted in < 15 remaining individuals) | V1 → V3 |
| ITA00261 | samples with >30% missing data | WHOLE GCU (filtering to 30% missing data resulted in < 15 remaining individuals) | V1 → V3 |
| ITA00075 | samples with >30% missing data (8x) | ITA00075-002, ITA00075-004, ITA00075-005, ITA00075-007, ITA00075-010, ITA00075-014, ITA00075-016, ITA00075-021 | V1 → V3 |
| ITA00133 | samples with >30% missing data | WHOLE GCU (filtering to 30% missing data resulted in < 15 remaining individuals) | V1 → V3 |
| ITA00165 | samples with >30% missing data | WHOLE GCU (filtering to 30% missing data resulted in < 15 remaining individuals) | V1 → V3 |

| | | | | |
|---|---|---|---|---|
| | ITA00270 | samples with >30% missing data | WHOLE GCU (filtering to 30% missing data resulted in < 15 remaining individuals) | V1 → V3 |
| *Pinus nigra* | AUT00143 | samples with >30% missing data (6x) | AUT00143-003, AUT00143-006, AUT00143-009, AUT00143-010, AUT00143-012, AUT00143-025 | V1 → V3 |
| | AUT00077 | sample with >30% missing data (1x) | AUT00077-013 | V1 → V3 |
| | ESP00062 | samples with >30% missing data | WHOLE GCU (filtering to 30% missing data resulted in < 15 remaining individuals) | V1 → V3 |
| | ESP00303 | samples with >30% missing data | WHOLE GCU (filtering to 30% missing data resulted in < 15 remaining individuals) | V1 → V3 |
| | ESP00349 | samples with >30% missing data | WHOLE GCU (filtering to 30% missing data resulted in < 15 remaining individuals) | V1 → V3 |
| | ESP00370 | samples with >30% missing data | WHOLE GCU (filtering to 30% missing data resulted in < 15 remaining individuals) | V1 → V3 |
| | ITA00240 | samples with >30% missing data (10x) | ITA00240-002, ITA00240-004, ITA00240-007, ITA00240-008, ITA00240-009, ITA00240-013, ITA00240-019, ITA00240-020, ITA00240-024, ITA00240-025 | V1 → V3 |
| | ITA00166 | samples with >30% missing data (2x) | ITA00166-017, ITA00166-023 | V1 → V3 |

| | | | | |
|---|---|---|---|---|
| | ROU00212 | samples with >30% missing data (4x) | ROU00212-002, ROU00212-003, ROU00212-009, ROU00212-019 | V1 → V3 |
| | TUR00104 | samples with >30% missing data (3x) | TUR00104-012, TUR00104-021, TUR00104-022 | V1 → V3 |
| | TUR00215 | samples with >30% missing data (4x) | TUR00215-002, TUR00215-005, TUR00215-013, TUR00215-021 | V1 → V3 |
| | TUR00219 | samples with >30% missing data (2x) | TUR00219-007, TUR00219-011 | V1 → V3 |
| *Pinus pinaster* | ESP00129 | samples with >30% missing data | WHOLE GCU (< 15 individuals) | V1 |
| *Populus alba* | PRT00006 | clonal population of 3 individuals | WHOLE GCU (filtering for clones/hybrids resulted in < 15 remaining individuals) | V1 |
| | ROU00352 | clones / putative hybrids with *P. tremula* (9x), samples with >30% missing data (14x) | WHOLE GCU (filtering for clones/hybrids resulted in < 15 remaining individuals) | V1 → V2 |
| *Populus nigra* | ESP00141 | *P. deltoides* and *P. nigra* var. *Italica* clones / hybrids, GCU with < 15 individuals | WHOLE GCU (< 15 individuals) | V1 |
| | ESP00360 | *P. deltoides* clones (2x), samples with missing data | WHOLE GCU (< 15 individuals) | V1 → V2, V2 → V3 |

| | | | | |
|---|---|---|---|---|
| | | >30% (6x), GCU with < 15 individuals | | |
| | ITA00045 | *P. deltoides* clones (5x) | ITA00045-016, ITA00045-017, ITA00045-018, ITA00045-020, ITA00045-021 | V1 → V2 |
| | ROU00189 | *P. deltoides* clones (2x) | ROU00189-004, ROU00189-023 | V1 → V2 |
| *Prunus avium* | BEL00007 | sample with >30% missing data (1x) | BEL00007-003 | V2 → V3 |
| | BGR00002 | samples with >30% missing data (2x) | BGR00002-007, BGR00002-016 | V2 → V3 |
| | CZE00156 | samples with >30% missing data | WHOLE GCU (filtering to 30% missing data resulted in < 15 remaining individuals) | V2 → V3 |
| | DEU00001 | samples with >30% missing data | WHOLE GCU (filtering to 30% missing data resulted in < 15 remaining individuals) | V2 → V3 |
| | ESP00082 | sample with >30% missing data (1x) | ESP00082-023 | V2 → V3 |
| | ESP00246 | samples from a planted cultivar (4x), samples with >30% missing data (21x) | WHOLE GCU (filtering to 30% missing data resulted in < 15 remaining individuals) | V1 → V2, V2 → V3 |
| | ESP00219 | samples with >30% missing data (2x) | ESP00219-010, ESP00219-019 | V2 → V3 |

| | | | | |
|---|---|---|---|---|
| | NLD00003 | samples with >30% missing data (6x) | NLD00003-005, NLD00003-008, NLD00003-012, NLD00003-018, NLD00003-023, NLD00003-025 | V2 → V3 |
| | TUR00228 | samples with >30% missing data (5x) | TUR00228-004, TUR00228-005, TUR00228-006, TUR00228-014, TUR00228-017 | V2 → V3 |
| | TUR00229 | GCU with < 15 individuals | WHOLE GCU (< 15 individuals) | V1 |
| | TUR00230 | GCU with < 15 individuals | WHOLE GCU (< 15 individuals) | V1 |
| | TUR00231 | GCU with < 15 individuals | WHOLE GCU (< 15 individuals) | V1 |
| *Quercus ilex* | ESP00053 | sample with >30% missing data (1x) | ESP00053-001 | V1 → V3 |
| | ESP00058 | sample with >30% missing data (1x) | ESP00058-004 | V1 → V3 |
| | ESP00061 | samples with >30% missing data (3x) | ESP00061-005, ESP00061-019, ESP00061-023 | V1 → V3 |
| | ESP00348 | samples with >30% missing data | WHOLE GCU (filtering to 30% missing data resulted in < 15 remaining individuals) | V1 → V3 |
| | ESP00152 | samples with >30% missing data (5x) | ESP00152-001, ESP00152-003, ESP00152-008, ESP00152-012, ESP00152-015 | V1 → V3 |
| | ESP00155 | samples with >30% missing data (3x) | ESP00155-016, ESP00155-023, ESP00155-025 | V1 → V3 |

| | | | | |
|---|---|---|---|---|
| | ESP00221 | samples with >30% missing data (10x) | ESP00221-001, ESP00221-002, ESP00221-016, ESP00221-018, ESP00221-020, ESP00221-021, ESP00221-022, ESP00221-023, ESP00221-024, ESP00221-025 | V1 → V3 |
| | ESP00300 | samples with >30% missing data (2x) | ESP00300-002, ESP00300-014 | V1 → V3 |
| | ESP00372 | species misidentification (actually *Quercus suber* GCU) | WHOLE GCU | V1 |
| | ESP00290 | samples with >30% missing data | WHOLE GCU (filtering to 30% missing data resulted in < 15 remaining individuals) | V1 → V3 |
| | ITA00043 | samples with >30% missing data (9x) | ITA00043-003, ITA00043-005, ITA00043-007, ITA00043-013, ITA00043-014, ITA00043-015, ITA00043-016, ITA00043-017, ITA00043-020 | V1 → V3 |
| | ITA00105 | samples with >30% missing data (8x) | ITA00105-102, ITA00105-104, ITA00105-105, ITA00105-107, ITA00105-109, ITA00105-114, ITA00105-119, ITA00105-122 | V1 → V3 |
| | SVN00059 | sample with >30% missing data (1x) | SVN00059-007 | V1 → V3 |
| *Quercus petraea* | AUT00006 | hybrid sample (1x), samples with >30% missing data (3x) | AUT00006-015, AUT00006-001, AUT00006-012, AUT00006-014 | V1 → V2, V2 → V3 |

| | | | |
|---|---|---|---|
| DEU00145 | samples with >30% missing data (7x) | DEU00145-003, DEU00145-006, DEU00145-007, DEU00145-009, DEU00145-014, DEU00145-015, DEU00145-016 | V2 → V3 |
| ESP00387 | samples with >30% missing data | WHOLE GCU (filtering to 30% missing data resulted in < 15 remaining individuals) | V2 → V3 |
| FRA00070 | GCU with < 15 individuals | WHOLE GCU (< 15 individuals) | V1 |
| FRA00052 | sample with >30% missing data (1x) | FRA00052-012 | V2 → V3 |
| GBR00016 | samples with >30% missing data | WHOLE GCU (filtering to 30% missing data resulted in < 15 remaining individuals) | V2 → V3 |
| GBR00015 | hybrid sample (1x), samples with >30% missing data | WHOLE GCU (filtering to 30% missing data resulted in < 15 remaining individuals) | V2 → V3 |
| ESP00274 | hybrid sample (1x), samples with >30% missing data (7x) | ESP00274-001, ESP00274-002, ESP00274-006, ESP00274-007, ESP00274-009, ESP00274-010, ESP00274-019, ESP00274-021 | V1 → V2, V2 → V3 |
| ROU00452 | samples with >30% missing data (7x) | ROU00452-001, ROU00452-003, ROU00452-007, ROU00452-010, ROU00452-015, ROU00452-018, ROU00452-020 | V2 → V3 |
| SVN00010 | hybrid sample (1x) | SVN00010-004 | V1 → V2 |

| | | | | |
|---|---|---|---|---|
| | SVN00032 | sample with >30% missing data (1x) | SVN00032-011 | V2 → V3 |
| | TUR00024 | samples with >30% missing data (5x) | TUR00024-003, TUR00024-013, TUR00024-014, TUR00024-016, TUR00024-018 | V2 → V3 |
| | TUR00111 | GCU with < 15 individuals | WHOLE GCU (< 15 individuals) | V1 |
| | TUR00114 | samples with >30% missing data (6x) | TUR00114-005, TUR00114-006, TUR00114-008, TUR00114-010, TUR00114-014, TUR00114-024 | V2 → V3 |
| *Quercus pubescens* | BIH00040 | sample with >30% missing data (1x) | BIH00040-022 | V2 → V3 |
| | HUN00008 | hybrid samples (2x), samples with >30% missing data (5x) | HUN00008-021, HUN00008-022, HUN00008-001, HUN00008-004, HUN00008-017, HUN00008-018, HUN00008-023 | V1 → V2, V2 → V3 |
| | HUN00010 | samples with >30% missing data (3x) | HUN00010-013, HUN00010-025, HUN00010-026 | V2 → V3 |
| | ROU00385 | samples with >30% missing data | WHOLE GCU (filtering to 30% missing data resulted in < 15 remaining individuals) | V2 → V3 |
| | SVN00040 | sample with >30% missing data (1x) | SVN00040-024 | V2 → V3 |
| *Quercus robur* | AUT00272 | samples with >30% missing data (10x) | AUT00272-003, AUT00272-009, AUT00272-011, AUT00272-013, AUT00272-014, AUT00272-015, | V2 → V3 |

| | | | | |
|---|---|---|---|---|
| | | | AUT00272-019, AUT00272-020, AUT00272-024, AUT00272-025 | |
| | AUT00104 | misclassified trees / putative hybrids (4x), samples with >30% missing data | WHOLE GCU (filtering to 30% missing data resulted in < 15 remaining individuals) | V1 → V2, V2 → V3 |
| | DEU00146 | samples with >30% missing data | WHOLE GCU (filtering to 30% missing data resulted in < 15 remaining individuals) | V2 → V3 |
| | ESP00242 | samples with >30% missing data (2x) | ESP00242-020, ESP00242-021 | V2 → V3 |
| | ROU00013 | sample with >30% missing data (1x) | ROU00013-010 | V2 → V3 |
| | FIN00042 | samples with >30% missing data | WHOLE GCU (filtering to 30% missing data resulted in < 15 remaining individuals) | V2 → V3 |
| | GBR00016 | samples with >30% missing data | WHOLE GCU (filtering to 30% missing data resulted in < 15 remaining individuals) | V2 → V3 |
| | ITA00045 | samples with >30% missing data | WHOLE GCU (filtering to 30% missing data resulted in < 15 remaining individuals) | V2 → V3 |
| | ITA00011 | samples with >30% missing data (6x) | ITA00011-001, ITA00011-002, ITA00011-008, ITA00011-013, ITA00011-017, ITA00011-018 | V2 → V3 |
| | ROU00137 | samples with >30% missing data | WHOLE GCU (filtering to 30% missing data resulted in < 15 remaining individuals) | V2 → V3 |

| | | | | |
|---|---|---|---|---|
| | ROU00181 | samples with >30% missing data | WHOLE GCU (filtering to 30% missing data resulted in < 15 remaining individuals) | V2 → V3 |
| | ROU00269 | misclassified tree / putative hybrid (1x), samples with >30% missing data (8x) | ROU00269-017, ROU00269-001, ROU00269-002, ROU00269-005, ROU00269-012, ROU00269-013, ROU00269-015, ROU00269-022, ROU00269-025 | V1 → V2, V2 → V3 |
| | SVN00009 | samples with >30% missing data (7x) | SVN00009-007, SVN00009-008, SVN00009-009, SVN00009-011, SVN00009-014, SVN00009-019, SVN00009-020 | V2 → V3 |
| | SVN00011 | sample with >30% missing data (1x) | SVN00011-014 | V2 → V3 |
| | ITA00258 | samples with >30% missing data (7x) | ITA00258-034, ITA00258-042, ITA00258-044, ITA00258-045, ITA00258-050, ITA00258-051, ITA00258-057 | V2 → V3 |
| | ITA00105 | sample with >30% missing data (1x) | ITA00105-222 | V2 → V3 |
| *Quercus suber* | ESP00372 | misclassified tree (actually *Q. ilex*; 1x), GCU with <15 individuals | WHOLE GCU (< 15 individuals) | V1 |
| *Taxus baccata* | AUT00049 | samples with >30% missing data (9x) | AUT00049-017, AUT00049-018, AUT00049-019, AUT00049-020, AUT00049-021, AUT00049-022, AUT00049-023, AUT00049-024, AUT00049-025 | V1 → V3 |

| | | | |
| --- | --- | --- | --- |
| AUT00130 | samples with >30% missing data | WHOLE GCU (filtering to 30% missing data resulted in < 15 remaining individuals) | V1 → V3 |
| AUT00185 | samples with >30% missing data | WHOLE GCU (filtering to 30% missing data resulted in < 15 remaining individuals) | V1 → V3 |
| AUT00274 | samples with >30% missing data | WHOLE GCU (filtering to 30% missing data resulted in < 15 remaining individuals) | V1 → V3 |
| DEU00009 | samples with >30% missing data | WHOLE GCU (filtering to 30% missing data resulted in < 15 remaining individuals) | V1 → V3 |
| DEU00147 | samples with >30% missing data (4x) | DEU00147-005, DEU00147-017, DEU00147-018, DEU00147-024 | V1 → V3 |
| ESP00078 | samples with >30% missing data | WHOLE GCU (filtering to 30% missing data resulted in < 15 remaining individuals) | V1 → V3 |
| ESP00340 | sample with >30% missing data (1x) | ESP00340-005 | V1 → V3 |
| GBR00016 | sample with >30% missing data (1x) | GBR00016-006 | V1 → V3 |
| ITA00269 | samples with >30% missing data (7x) | ITA00269-003, ITA00269-006, ITA00269-011, ITA00269-012, ITA00269-015, ITA00269-016, ITA00269-021 | V1 → V3 |

| | | | | |
|---|---|---|---|---|
| | NLD00005 | samples with >30% missing data (3x) | NLD00005-008, NLD00005-010, NLD00005-016 | V1 → V3 |
| | SVN00036 | samples with >30% missing data | WHOLE GCU (filtering to 30% missing data resulted in < 15 remaining individuals) | V1 → V3 |
| | TUR00224 | samples with >30% missing data (3x) | TUR00224-001, TUR00224-007, TUR00224-015 | V1 → V3 |
| *Torminalis glaberrima* | AUT00154 | samples with >30% missing data (2x) | AUT00154-009, AUT00154-017 | V2 → V3 |
| | BIH00043 | sample with >30% missing data (1x) | BIH00043-004 | V2 → V3 |
| | BGR00003 | sample with >30% missing data (1x) | BGR00003-007 | V2 → V3 |
| | CZE00004 | sample with >30% missing data (6x) | CZE00004-003, CZE00004-008, CZE00004-009, CZE00004-010, CZE00004-011, CZE00004-013 | V2 → V3 |
| | DEU00024 | sample with >30% missing data (3x) | DEU00024-006, DEU00024-013, DEU00024-018 | V2 → V3 |
| | DEU00097 | samples with >30% missing data (2x) | DEU00097-011, DEU00097-013 | V2 → V3 |
| | SVN00017 | samples with >30% missing data (2x) | SVN00017-021, SVN00017-022 | V2 → V3 |

**Table S3:** Number of SNPs in filtered datasets at various maximum missing data thresholds: 0.8 (the one used in Pinosio et al. 2026), 0.5 (an intermediate value), and 0.3 (the one used in this study).

| **Species** | **Maximum missing data threshold** | | |
| --- | --- | --- | --- |
| | **0.8** | **0.5** | **0.3** |
| *Abies alba* | 65627 | 61169 | 54783 |
| *Abies nebrodensis* | 16828 | 15259 | 13347 |
| *Betula pendula* | 90480 | 83655 | 74733 |
| *Castanea sativa* | 64209 | 59433 | 54103 |
| *Fagus sylvatica* | 89758 | 80114 | 70402 |
| *Fraxinus excelsior* | 218854 | 206222 | 184847 |
| *Malus sylvestris* | 112019 | 99563 | 87325 |
| *Picea abies* | 72543 | 63254 | 56001 |
| *Pinus halepensis* | 34668 | 24061 | 20008 |
| *Pinus nigra* | 93966 | 81915 | 73198 |
| *Pinus pinaster* | 9418 | 9418 | 9418 |
| *Pinus pinea* | 4840 | 4840 | 4840 |
| *Pinus sylvestris* | 45998 | 45998 | 45998 |
| *Populus alba* | 8776 | 8769 | 8769 |
| *Populus nigra* | 11485 | 11476 | 11476 |
| *Prunus avium* | 46430 | 41864 | 37030 |
| *Quercus ilex* | 217983 | 195987 | 173545 |
| *Quercus petraea* | 310336 | 300857 | 269631 |
| *Quercus pubescens* | 225133 | 201535 | 174711 |
| *Quercus robur* | 257229 | 244400 | 218701 |
| *Quercus suber* | 71465 | 63133 | 50716 |
| *Taxus baccata* | 52533 | 48711 | 43310 |
| *Torminalis glaberrima* | 51348 | 46505 | 41198 |

**Table S4:** Summary of mixed-effects models fitted in a Bayesian framework, including model specifications, fixed-effect estimates, and directional hypothesis tests. One-sided 95% credible intervals (CIs) for predictors are reported because we specifically test for a negative correlation between genetic diversity and restoration rates, corresponding to a positive correlation with resilience. *N*: number of observations.

| Model | Restoration rate | Genetic diversity | *N* /<br>GENSID levels | Predictor β<br>[one-sided 95% CIs] | Posterior<br>$Pr(β < 0)$ | Evidence ratio<br>$(β < 0)$ | $σ^2_{GENSID}$<br>[95% CIs] |
| --- | --- | --- | --- | --- | --- | --- | --- |
| *model 1* | $λ_{AC1}$ | *stHs*<br>(23 species) | 202 / 29 | -0.08<br>[-0.16, 0.00] | 0.96 | 23.3 | 0.14<br>[0.04, 0.34] |
| *model 1* | $λ_{var}$ | *stHs*<br>(23 species) | 188 / 29 | -0.02<br>[-0.09, 0.05] | 0.66 | 1.9 | 0.27<br>[0.12, 0.56] |
| *model 2* | $λ_{AC1}$ | *Hs*<br>(17 species) | 156 / 27 | -2.74<br>[-5.35, -0.15] | 0.96 | 23.4 | 0.06<br>[0.00, 0.21] |
| *model 2* | $λ_{var}$ | *Hs*<br>(17 species) | 144 / 27 | 0.68<br>[-1.31, 2.69] | 0.29 | 0.4 | 0.20<br>[0.01, 0.62] |
| *model 2* | $λ_{AC1}$ | π<br>(17 species) | 156 / 27 | -24.02<br>[-126.37, 74.06] | 0.65 | 1.9 | 0.05<br>[0.00, 0.21] |
| *model 2* | $λ_{var}$ | π<br>(17 species) | 144 / 27 | -21.45<br>[-92.27, 49.73] | 0.69 | 2.2 | 0.21<br>[0.01, 0.64] |

**Table S5:** Summary of mixed-effects models fitted in a Bayesian framework reporting convergence diagnostics and leave-one-out (LOO) cross-validation metrics. Reported metrics include the maximum $\hat{R}$, minimum bulk and tail effective sample size (ESS), number of divergent transitions, expected log predictive density $\text{elpd}_{\text{LOO}}$, effective number of parameters $p_{\text{LOO}}$, LOO information criterion (LOOIC), and the percentage of observations with flagged Pareto $k$ values. Standard errors (SE) are provided for LOO-based metrics. $\hat{R}$, ESS, and divergent transitions assess MCMC convergence, while Pareto $k$ values evaluate the reliability of the LOO approximation.

| Model | Restoration rate | Genetic diversity | $\hat{R}_{\text{max}}$ | $\text{ESS}_{\text{min}}$ (bulk / tail) | Divergent transitions | $\text{elpd}_{\text{LOO}}$ (SE) | $p_{\text{LOO}}$ (SE) | LOOIC (SE) | Pareto $k$ flagged (%) |
|---|---|---|---|---|---|---|---|---|---|
| *model 1* | $\lambda_{\text{AC1}}$ | *stHs* (23 species) | 1.00 | 9,253 / 12,536 | 0 | -188.6 (15.0) | 20.9 (3.8) | 377.3 (30.0) | 0 / 202 (0%) |
| *model 1* | $\lambda_{\text{var}}$ | *stHs* (23 species) | 1.00 | 6,343 / 11,007 | 0 | -158.1 (14.9) | 30.9 (7.1) | 316.2 (29.8) | 5 / 188 (2.6%) |
| *model 2* | $\lambda_{\text{AC1}}$ | *Hs* (17 species) | 1.00 | 6,555 / 8,226 | 0 | -143.7 (13.2) | 21.2 (4.0) | 287.4 (26.4) | 0 / 156 (0%) |
| *model 2* | $\lambda_{\text{var}}$ | *Hs* (17 species) | 1.00 | 3,595 / 4,706 | 0 | -122.5 (19.0) | 34.5 (14.8) | 245.0 (38.0) | 4 / 144 (2.8%) |
| *model 2* | $\lambda_{\text{AC1}}$ | $\pi$ (17 species) | 1.00 | 6,436 / 6,073 | 0 | -144.8 (13.7) | 22.0 (4.2) | 289.6 (27.5) | 0 / 156 (0%) |
| *model 2* | $\lambda_{\text{var}}$ | $\pi$ (17 species) | 1.00 | 3,423 / 3,867 | 0 | -122.3 (19.0) | 34.6 (14.8) | 244.7 (38.0) | 4 / 144 (2.8%) |
| *model 3* | $\lambda_{\text{AC1}}$ | *Hs* (17 species) | 1.00 | 2,157 / 3,938 | 0 | -155.9 (12.1) | 41.0 (5.6) | 311.9 (24.2) | 9 / 156 (5.8%) |
| *model 3* | $\lambda_{\text{var}}$ | *Hs* (17 species) | 1.00 | 2,514 / 4,690 | 0 | -138.2 (15.0) | 46.1 (9.6) | 276.4 (29.9) | 10 / 144 (6.9%) |

| | | | | | | | | | |
|---|---|---|---|---|---|---|---|---|---|
| *model 3* | $\lambda_{\text{AC1}}$ | π<br>(17 species) | 1.00 | 3,037 / 6,436 | 0 | -157.0<br>(11.7) | 39.0<br>(5.5) | 313.9<br>(23.4) | 10 / 156<br>(6.4%) |
| *model 3* | $\lambda_{\text{var}}$ | π<br>(17 species) | 1.00 | 3,841 / 7,956 | 0 | -148.9<br>(17.8) | 46.0<br>(12.2) | 297.8<br>(35.7) | 10 / 144<br>(6.9%) |

**Table S6:** Species-specific slopes relating genetic diversity to restoration rates (*model 3*) for the 17 tree species genotyped using SPET. The table reports posterior mean slopes, one-sided 95% credible intervals (CIs), and posterior probabilities of a negative association. More negative slopes indicate a stronger negative association between genetic diversity and restoration rates, corresponding to a stronger positive association with resilience.

| **Species** | **Lag-1 autocorrelation restoration rate ($\lambda_{AC1}$)** | | | | **Variance-based restoration rate ($\lambda_{var}$)** | | | |
| --- | --- | --- | --- | --- | --- | --- | --- | --- |
| | **Gene diversity ($H_s$)** | | **Nucleotide diversity ($\pi$)** | | **Gene diversity ($H_s$)** | | **Nucleotide diversity ($\pi$)** | |
| | **Predictor $\beta$ [one-sided 95% CIs]** | **Posterior $Pr(\beta < 0)$** | **Predictor $\beta$ [one-sided 95% CIs]** | **Posterior $Pr(\beta < 0)$** | **Predictor $\beta$ [one-sided 95% CIs]** | **Posterior $Pr(\beta < 0)$** | **Predictor $\beta$ [one-sided 95% CIs]** | **Posterior $Pr(\beta < 0)$** |
| *Abies alba* | 66.6 [-0.8, 133.6] | 0.05 | 1038.1 [-26.9, 2083.7] | 0.05 | 45.4 [-18.5, 109.6] | 0.12 | -105.5 [-1167.7, 968.3] | 0.57 |
| *Betula pendula* | -42.5 [-88.1, 3.3] | 0.94 | -939.6 [-1957.5, 74.2] | 0.94 | -27.3 [-72.0, 17.1] | 0.84 | -633.2 [-2034.2, 770.5] | 0.78 |
| *Castanea sativa* | -26.0 [-41.3, -10.8] | 0.99 | -1837.5 [-2868.2, -806.3] | 0.99 | -1.7 [-16.5, 13.0] | 0.58 | 51.2 [-1014.0, 1120.1] | 0.47 |
| *Fagus sylvatica* | -12.3 [-43.9, 19.6] | 0.74 | -430.1 [-1426.3, 579.8] | 0.76 | 10.6 [-19.2, 41.0] | 0.28 | 190.8 [-822.5, 1200.8] | 0.38 |
| *Fraxinus excelsior* | 16.2 [-6.1, 38.4] | 0.12 | 350.3 [-125.7, 826.1] | 0.11 | 8.1 [-12.6, 29.0] | 0.26 | 243.4 [-224.3, 712.8] | 0.20 |
| *Malus sylvestris* | 30.3 [-10.7, 71.8] | 0.11 | 749.7 [-184.2, 1685.3] | 0.09 | 28.8 [-9.9, 67.4] | 0.11 | 745.6 [-190.3, 1674.5] | 0.09 |

| | | | | | | | | |
|---|---|---|---|---|---|---|---|---|
| *Picea abies* | -19.3<br>[-113.2, 75.2] | 0.63 | -3.6<br>[-715.1, 716.0] | 0.50 | -161.5<br>[-249.4, -73.0] | 0.99 | -261.2<br>[-978.3, 456.9] | 0.73 |
| *Pinus halepensis* | -4.9<br>[-17.6, 7.8] | 0.73 | -264.9<br>[-922.6, 402.7] | 0.75 | -4.1<br>[-16.1, 7.9] | 0.71 | -237.4<br>[-909.2, 426.7] | 0.72 |
| *Pinus nigra* | 83.7<br>[-80.2, 247.8] | 0.20 | -105.0<br>[-1723.9, 1509.4] | 0.54 | 76.4<br>[-137.1, 292.2] | 0.28 | 283.4<br>[-1947.3, 2518.4] | 0.42 |
| *Prunus avium* | 5.0<br>[-14.7, 24.9] | 0.34 | 421.6<br>[-1030.2, 1882.0] | 0.32 | 2.6<br>[-16.0, 21.6] | 0.41 | 383.7<br>[-1081.6, 1868.6] | 0.34 |
| *Quercus ilex* | -90.2<br>[-196.2, 15.2] | 0.92 | -209.8<br>[-1186.6, 763.0] | 0.64 | -100.9<br>[-203.9, 1.7] | 0.95 | -389.9<br>[-1377.4, 591.5] | 0.74 |
| *Quercus petraea* | -158.6<br>[-444.4, 127.9] | 0.82 | -827.4<br>[-2960.0, 1288.4] | 0.74 | -98.3<br>[-362.0, 168.9] | 0.73 | -975.8<br>[-3107.4, 1148.8] | 0.78 |
| *Quercus pubescens* | -92.2<br>[-995.4, 820.0] | 0.57 | -1553.8<br>[-4301.9, 1171.3] | 0.83 | -254.0<br>[-1118.2, 617.5] | 0.69 | -1487.8<br>[-4270.7, 1265.6] | 0.81 |
| *Quercus robur* | -19.5<br>[-135.7, 96.9] | 0.61 | 314.6<br>[-774.1, 1410.0] | 0.32 | -55.3<br>[-167.4, 55.2] | 0.79 | 365.2<br>[-919.3, 1646.6] | 0.32 |
| *Quercus suber* | 41.1<br>[-10.9, 93.3] | 0.10 | 458.5<br>[-1020.8, 1929.6] | 0.30 | 48.6<br>[-0.6, 97.4] | 0.05 | 675.9<br>[-802.8, 2162.2] | 0.22 |
| *Taxus baccata* | -10.2<br>[-28.6, 8.2] | 0.82 | -625.0<br>[-1552.5, 292.6] | 0.87 | -4.4<br>[-23.7, 14.8] | 0.65 | -311.6<br>[-1271.0, 643.1] | 0.7 |
| *Torminalis glaberrima* | 15.9<br>[-1.8, 33.5] | 0.07 | -723.4<br>[-1497.8, 39.4] | 0.94 | 21.2<br>[4.7, 37.5] | 0.02 | -501.0<br>[-1277.9, 269.0] | 0.86 |

**Supplementary Methods S1**: Theoretical basis for the estimation of resilience from vegetation time series.

*Theoretical framework*

In dynamical systems theory, the resilience of a stable equilibrium can be characterised by the rate at which the system returns to that equilibrium following a small perturbation. Consider a one-dimensional system near a stable fixed point $x^*$, described by:

$$dx/dt = f(x)$$

where $f(x^*) = 0$. For small deviations $\xi = x - x^*$ from equilibrium, the dynamics can be linearised:

$$d\xi/dt = \lambda\xi$$

where $\lambda = df/dx|_{\{x=x^*\}}$ is the coefficient (eigenvalue) of the linearised system, with $\lambda < 0$ for a stable equilibrium. The solution is $\xi(t) = \xi_0 \, e^{\lambda t}$, describing exponential relaxation back to equilibrium with rate $|\lambda|$. More negative values of the restoration rate, $\lambda$, correspond to faster recovery, i.e., higher resilience.

The concept can be illustrated by the ball in a potential well analogy (see Figure 2 in the main text). A system with high resilience sits in a deep, steep well: perturbations are quickly corrected by strong restoring forces. A system with low resilience sits in a shallow well: restoring forces are weak, recovery is slow, and the system may be close to a tipping point where the basin of attraction ends. Near a bifurcation point (at the edge of the well), $\lambda \rightarrow 0$ and the system exhibits critical slowing down as it takes progressively longer to recover from perturbations (Scheffer et al. 2009).

To estimate $\lambda$ from an observed time series of perturbations, we model the system's fluctuations around equilibrium as an Ornstein–Uhlenbeck (OU) process, which adds stochastic forcing to the linearised dynamics (Dijkstra 2013; Gardiner 1985):

$$dX = \lambda X \, dt + \sigma \, dW$$

where $X$ represents deviations from the equilibrium state, $\lambda < 0$ is the restoring rate, $\sigma$ quantifies the intensity of stochastic perturbations (environmental noise), and $W$ is a Wiener process (representing a continuous stream of small environmental perturbations). This forms a simple continuous model of an equilibrium-reverting stochastic process (Boers et al. 2022; Smith and Boers 2023).

Discretising the OU process into equal time steps $\Delta t$ yields a first-order autoregressive process:

$$X_{\{n+1\}} = \alpha \, X_n + \sigma_\eta \, \epsilon_n$$

where $\alpha = e^{\lambda\Delta t}$ is the lag-1 autocorrelation coefficient, which determines the strength of the dependence on the previous value and is directly related to the restoration rate,

$\lambda$; $\epsilon$ refers to the stochastic displacement with standard deviation $\sigma_\eta$. From this, it follows that the 1-lag autocorrelation (AC1) between consecutive timesteps (with $\Delta t = 1$) is (Ives 1995):

$$\lambda_{AC1} = \ln(\alpha)$$

Meanwhile the variance of the process is (Ives 1995):

$$V[X] = \sigma_\eta^2 / (1 - \alpha^2)$$

which can be rearranged to:

$$\lambda_{var} = ½ \ln(1 - \sigma_\eta^2 / V[X])$$

A regression-based approach using the slope of a linear regression of $X_{\{n+1\}}$ on $X_n$ provides the lag-1 autocorrelation, $\alpha$, whilst $\sigma_\eta$ may be estimated from the variance of the regression residuals (Boers 2021). Therefore, we have two comparative estimations of the recovery or restoration rate, $\lambda$, defined via lag-1 autocorrelation and the variance. We see that rising autocorrelation ($\alpha \rightarrow 1$) and variance indicates $\lambda \rightarrow 0$, i.e. a slowdown in the system and decline in resilience. The two separately calculated metrics can act as a cross check on the other, corroborating or refuting potential trends and patterns (Smith and Boers 2023).

### *Application to forest ecosystems*

In forest ecosystems, the state variable X is represented by the deseasonalised and detrended kNDVI (kernel Normalized Difference Vegetation Index). The natural fluctuations of kNDVI reflect the vegetation response to continuous environmental perturbations (e.g. weather variability, minor droughts, insect pressure). Under the CSD framework, these small fluctuations contain information about the ecosystem's restoring capacity: a forest with strong restoring forces will rapidly damp perturbations (low AC1, low variance, strongly negative $\lambda$), while a forest approaching a stressed or degraded state will exhibit sluggish dynamics (high AC1, high variance, $\lambda$ approaching zero).

It should be noted that the CSD framework measures engineering resilience (recovery rate) and does not, by itself, imply the existence of alternative stable states or predict tipping points (Bathiany et al. 2024). The restoration rate, $\lambda$, quantifies how quickly the forest returns towards its equilibrium state after small perturbations, and is informative for forest dynamics regardless of a critical transition.

### *References*


Bathiany, S., Bastiaansen, R., Bastos, A., Blaschke, L., Lever, J., Loriani, S. *et al.* (2025). Ecosystem resilience monitoring and early warning using Earth observation data: challenges and outlook. *Surv. Geophys.*, 46, 265–301.

Boers, N. (2021). Observation-based early-warning signals for a collapse of the Atlantic Meridional Overturning Circulation. *Nat. Clim. Change*, 11, 680–688.

Dijkstra, H.A. (2013). *Nonlinear Climate Dynamics*. Cambridge University Press, Cambridge.

Gardiner, C. (1985). *Handbook of Stochastic Methods for Physics, Chemistry, and the Natural Sciences*. Springer, Berlin.

Ives, A.R. (1995). Measuring resilience in stochastic systems. *Ecol. Monogr.*, 65, 217–233.

Scheffer, M., Bascompte, J., Brock, W.A., Brovkin, V., Carpenter, S.R. *et al.* (2009). Early-warning signals for critical transitions. *Nature*, 461, 53–59.

Smith, T. & Boers, N. (2023). Reliability of vegetation resilience estimates depends on biomass density. *Nat. Ecol. Evol.*, 7, 1799–1808.

Smith, T., Traxl, D. & Boers, N. (2022). Empirical evidence for recent global shifts in vegetation resilience. *Nat. Clim. Change*, 12, 477–484.
